# A novel approach to identify aquatic pollutants that could select for antimicrobial resistance: compound prioritisation for environmental risk assessment research

**DOI:** 10.64898/2026.12.03.771095

**Authors:** Emma Rossiter, April Hayes, Mario Recker, Wiebke Schmidt, Angus Buckling, William Gaze, Barbara Kasprzyk-Hordern, Aimee Murray

## Abstract

The rapid introduction of chemicals into the environment has exceeded the proposed planetary boundary for “novel entities”, meaning that pollution is occurring at a rate beyond our capacity to monitor and manage. Bacteria in aquatic environments encounter a plethora of chemicals, yet experimental data on their biological effects, including their potential to select for antimicrobial resistance (AMR), are limited. This prevents their comprehensive environmental risk assessment. We propose that insights from antibiotic physicochemical properties and Gram-negative bacterial membrane permeability can be used to identify and prioritise pollutants for future study.

We used physicochemical properties associated with Gram-negative bacteria uptake and intracellular accumulation to evaluate a diverse set of 100 pollutants. Our goal was not to ascribe co-selective activity, but to identify pollutants with the potential for uptake and accumulation, and hence potential antimicrobial activity, to be prioritised for further study. We grouped pollutants into three prioritisation categories: 1) favourable for both porin-mediated uptake and intracellular accumulation, 2) favourable for porin-mediated uptake, and 3) accumulation potential. This framework highlighted 18 compounds, notably non-antibiotic drugs and metabolites, including: metformin, guanylurea, sitagliptin, amphetamine, gabapentin, ketamine, and sertraline, for further investigation for antimicrobial activity and potential AMR selection at environmentally relevant concentrations.

**Graphical Abstract:** Created in BioRender. Rossiter, E. (2026) https://BioRender.com/6t43a0i

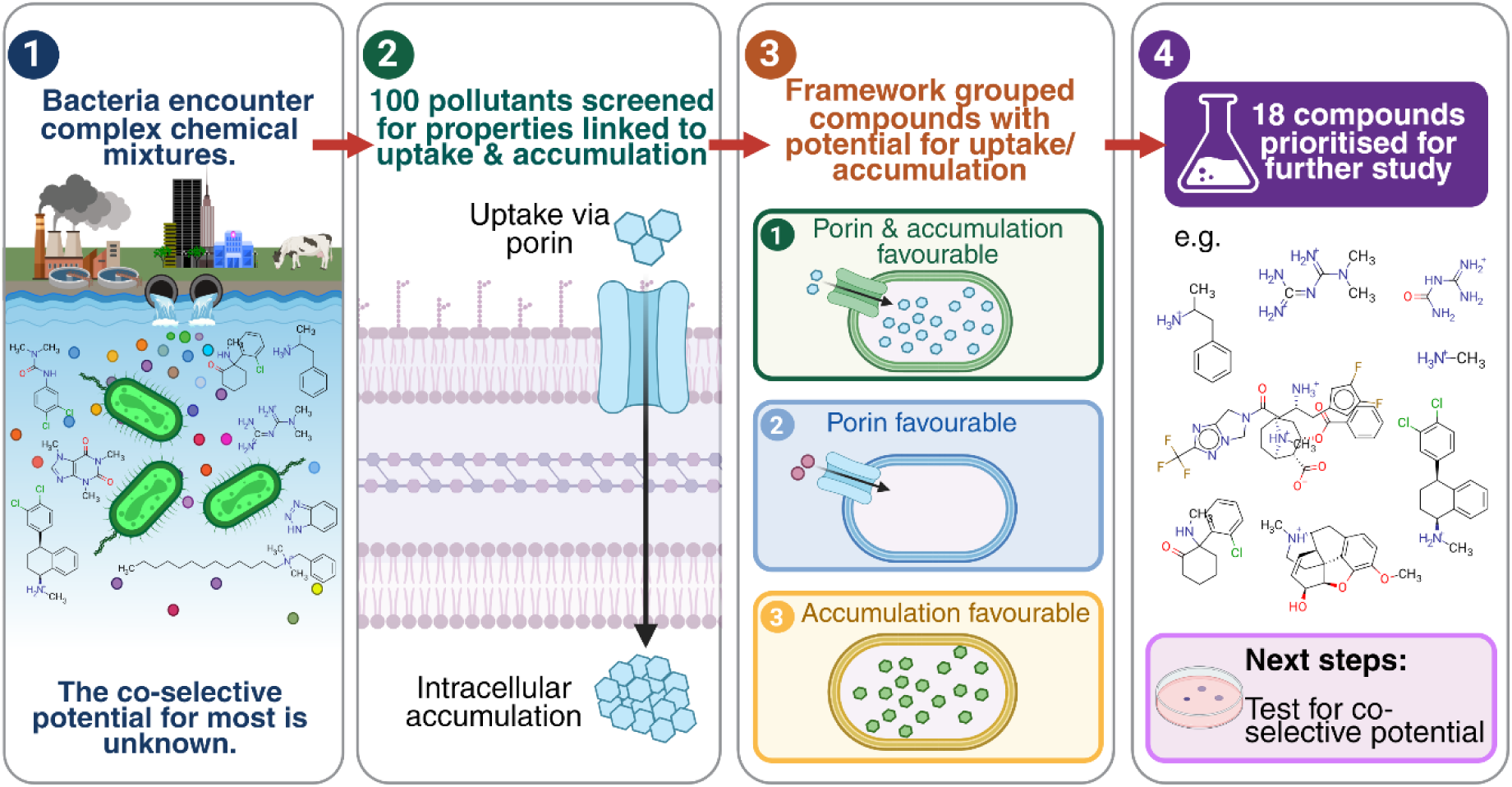

## Introduction

Antimicrobial resistance (AMR) poses a risk to human, animal, and plant health. In 2021, 1.14 million deaths were directly attributed to, and 4.71 million deaths associated with, bacterial AMR^1^. By 2050, these are predicted to rise to 1.91 million and 8.22 million, respectively^2^. Although exposure to antibiotics is the most well-characterised mechanism through which resistance arises^3^, non-antibiotic compounds can also co-select for antibiotic resistance^4–8^. Wastewater treatment plants (WWTPs), pharmaceutical manufacturing effluents, and agricultural runoff introduce complex mixtures of antibiotics, non-antibiotic drugs (NADs), biocides and metals into surface waters^5,7,9–11^. In these environments, measured environmental concentrations (MECs) of antibiotics can reach minimal selective concentrations (MSCs) – the lowest concentration that can select for resistance^12^, and in extreme cases, minimum inhibitory concentrations (MICs) – complete growth inhibition^13^. Additionally non-antibiotic compounds detected in these environments, such as carbamazepine^14–16^, antidepressants^17–21^, non-steroidal anti-inflammatory drugs^22–25^ and biocides^26–31^, have been implicated in co-selection for antibiotic resistance genes (ARGs), increased transfer of ARGs, and bacterial stress responses that facilitate ARG acquisition.

Experimental work on co-selection has focused on pollutants with known antimicrobial activity, prior evidence of co-selective potential (e.g. biocides), relatively high MECs or those which are also clinically relevant (e.g. non-antibiotic drugs)^7,32,33^. However, research relating to antimicrobial and co-selective activity is lacking for many of the thousands of environmental contaminants reported globally. In 2023, a 50-year bibliometric analysis of environmental monitoring identified 19,776 unique CAS Registry Numbers that have been measured as analytes in environmental media, representing a substantial number of chemicals investigated as environmental pollutants^34^. Furthermore, the rapid rate at which synthetic chemicals, materials, and other anthropogenic substances are produced, used, and released into the environment has greatly outpaced our capacity to evaluate, monitor, and manage their risks. This is consistent with the proposed “transgression” of the planetary boundary for “novel entities”, where it is not just toxicity that is of concern, but the ever-increasing gap between the speed and scale of chemical production and release, and our capacity for risk assessment, regulation, and environmental monitoring^35,36^.

Decades of antibiotic research have identified key physicochemical properties that facilitate uptake and intracellular accumulation in bacteria^37–52^, yet this wealth of knowledge has not yet been directly applied to environmental pollutants. If we understand how antibiotics enter and accumulate within bacterial cells, we can use those same principles to identify pollutants that share similar properties and use this for prioritisation when testing potential AMR co-selective effects. A retrospective analysis of antibiotic classes based on their physicochemical properties found that Gram-negative-active compounds were generally more hydrophilic and had higher relative polar surface area (PSA) than Gram-positive active compounds and typical commercial non-antibiotic drugs ^41^. Furthermore, a molecular weight cut-off of approximately 600 Da was observed for Gram-negative antibiotics that rely on porin-mediated entry^41^.

These findings highlight the differences in the cell envelope architecture between Gram-positive and Gram-negative bacteria. Gram-positive bacteria are made up of a thick, mesh-like peptidoglycan cell wall encapsulating the cell membrane, which is permissive to small, hydrophilic and globular molecules^53,54^. In contrast, Gram-negative bacteria have an additional outer membrane, composed of lipopolysaccharide, phospholipids, lipoproteins, and porins, forming a tightly packed, highly selective permeability barrier that slows diffusion of many hydrophobic compounds^54,55^. Porins on the Gram-negative outer membrane allows for the uptake of small hydrophilic compounds up to approximately 600 Da^39,46^ and are the main uptake route for hydrophilic antibiotics such as fluoroquinolones, penicillins, cephalosporins, and carbapenems^46,56,57^.

Within porins, there is an asymmetrical distribution of different charges, resulting in a transverse electrical field allowing for the permeation of charged compounds^48^. Permeation through porins is favoured by cationic compounds and zwitterionic compounds, which have greater permeability compared to neutral analogues, while anionic compounds are less favourable due to electrostatic repulsion^45,46^. OmpF and OmpC porins in *Escherichia coli,* and their orthologues in other bacteria, prefer zwitterionic over anionic molecules^37^. For example, permeability to zwitterionic ϐ-lactams was found to be 50-60 times greater than that of mono-anionic ϐ-lactams in *E. coli*^58^.

The “eNTRy rules” ^59^ which were defined based on previous research^44,60,61^, are predictive rules for the accumulation of small molecules in Gram-negative bacteria. Compounds which meet e**<u>NTRy</u>** rules^44,59^ are characterised as those that possess an ionisable **<u>n</u>**itrogen, exhibit low **t**hree-dimensionality and are relatively **<u>r</u>**igid (i.e. low flexibility), with no more than five rotatable bonds. Positively charged compounds were found to be most likely to accumulate, with those containing primary amines demonstrating superior accumulation; in *E. coli*, this was independent of molecular weight and cLogD₇.₄^44^. Although accumulation studies do not directly correlate with porin permeability, the enhanced accumulation resulting from the addition of a primary amine is relative to the intrinsic negative electrostatic potential within porins^46^. Non-primary amines may still accumulate, though accumulation diminished with increasing substitution on the amine^44^. Later studies found that guanidinium-containing compounds meeting eNTRy rules demonstrated similar levels of accumulation to those containing primary amines and retain accumulation capacity up to eight rotatable bonds^49^.

Here, we combine these physiochemical properties related to porin mediated uptake in Gram–negative bacteria (i.e., porin-favourable hydrophilicity, charge and molecular weight), with properties associated with small molecule intracellular accumulation in Gram-negative bacteria (eNTRy rules) and apply it to a framework to conduct a screening process, prioritising compounds for future experimental investigation that are most likely to affect bacterial cells. Our goal is not to claim antimicrobial activity or ability to co-select for resistance by these compounds. It is to identify pollutants that could be prioritised for further research into their co-selective penitential, based on whether they (1) have properties associated with outer-membrane permeability in Gram-negative bacteria, (2) possess features associated with intracellular accumulation (associated with reduced efflux) or (3) sit at the intersection of both parameters. We propose this approach as one possible strategy to manage the increasing disparity between rate of data generation and number of environmental pollutants requiring assessment.

## Methods

All R scripts, input data, data used and generated in this study are deposited at Zenodo and in the GitHub repository: https://github.com/e-l-rossiter/Rossiter_et_al_physchem_pollutants.

### Non-antibiotic pollutant dataset

A total of 100 non-antibiotic aquatic pollutants were compiled by name from published sources listed in Table S1.1. Pollutant selection was not systematic nor exhaustive but was intended to broadly represent compounds encountered in aquatic environments and driven by the number of studies undertaken. Compounds were restricted to those with a molecular weight ≤600 Da, in line with the molecular-weight range associated with porin-mediated uptake^41^. Pollutants were grouped by use type into the following categories: industrial chemicals, n=27; non-antibiotic drugs and lifestyle products, n=32; pesticides, n=26; metabolites, n=13; and other, n=2 (Table 1).

**Table 1:** Non-antibiotic pollutants evaluated in this study. Italicised compounds denote those present in more than one use group.

| **Use Group** | **Use Type** | **Compound Names** |
|---|---|---|
| **Industrial chemicals (n=27)** | **Aromatic chemical intermediates** | 5-Amino-2-methylphenol; N, N-dimethylaniline; nitrobenzene; 1-naphthylamine; 2-naphthylamine; 2(3H)-benzothiazolone; 4-phenoxybutyric acid; aniline |
|  | **Other chemical intermediates** | Methylamine; p-benzoquinone |
|  | **Fragrance chemicals** | Tonalide; linalool; terpineol |
|  | **Petrochemical Solvents** | 1-Decanol; cyclohexanone; ethylbenzene |
|  | **Antioxidants/antiozonants** | Diphenylamine; N-phenyl-1-naphthylamine |
|  | **Corrosion inhibitors** | 1H-benzotriazole; 5-methyl-1H-benzotriazole |
|  | **Detergent chemicals** | Ethylenediaminetetraacetic acid; N, N, N’, N'-tetraacetylethylenediamine |
|  | **Polycyclic aromatic hydrocarbons** | Acenaphthene; fluoranthene |
|  | **Resin monomer** | Melamine |
|  | **UV/photochemical additive** | Benzophenone |
|  | **Vulcanization inhibitor** | N-nitrosodiphenylamine |
| **NADs & LSPs (n=32)** | **Antidepressants** | Amitriptyline; citalopram; fluoxetine; *ketamine*; sertraline; venlafaxine |
|  | **Antipyretics – NSAIDs** | Acetylsalicylic acid; diclofenac; ibuprofen; naproxen |
|  | **Antipyretics – Other** | Acetaminophen |
|  | **Opioids** | Codeine; hydrocodone; morphine; tramadol |
|  | **Stimulants** | Amphetamine; caffeine; c*ocaine*; modafinil |
|  | **Anaesthetics** | *Cocaine; ketamine*; lidocaine |
|  | **Antiepileptics** | Carbamazepine; gabapentin; lamotrigine |
|  | **Antidiabetics** | Sitagliptin; metformin; gliclazide |
|  | **β-blockers** | Atenolol; sotalol |
|  | **Oestrogens** | Estradiol; estriol |
|  | **Antihistamine** | Cetirizine |
|  | **Acid-reducing agent** | Ranitidine |
| **Pesticides (n=26)** | **Herbicide - Cellulose synthesis inhibitor** | Dichlobenil |
|  | **Herbicide - Microtubule inhibitor** | Propyzamide |
|  | **Herbicide - PSII inhibitors** | Atrazine; bentazone; diuron; simazine; terbutryn |
|  | **Herbicide - SDPS inhibitor** | Aclonifen |
|  | **Herbicide - Synthetic auxins** | (2,4-dichlorophenoxy) acetic acid; 2-methyl-4-chlorophenoxyacetic acid; dicamba; methylchlorophenoxypropionic acid |
|  | **Herbicide - VLCFA inhibitors** | Flufenacet; metazachlor |
|  | **Insecticide ACC inhibitor** | Spirotetramat |
|  | **Insecticide: AChE inhibitors** | Isoprocarb; schradan |
|  | **Insecticide: GABA-gated chloride channel blocker** | Fipronil |
|  | **Insecticide: Insect repellent** | N, N-diethyl-m-toluamide |
|  | **Insecticide: nAChR competitive modulators** | Flupyradifurone; acetamiprid; clothianidin; imidacloprid |
|  | **Insecticide: Ryanodine receptor modulators** | Chlorantraniliprole; cyantraniliprole |
|  | **Insecticide: Sodium channel blocker** | Metaflumizone |
| **Metabolites (n=13)** | **NAD & LSP metabolites** | 10,11-dihydroxycarbamazepine; 2-hydroxyibuprofen; acetaminophen sulphate; benzoylecgonine; carbamazepine-10,11-epoxide; clofibric acid; cotinine; guanyl urea |
|  | **Herbicide metabolites** | ((4-Fluorophenyl) (propan-2-yl) carbamoyl) methanesulfonic acid; 2,6-dichlorobenzamide; chloridazon-desphenyl; metazachlor ESA |
|  | **Insecticide metabolites** | Fipronil sulfone |
| **Other (n=2)** | **Personal care products** | Salicylic acid; sulisobenzone |

**Abbreviations**: ACC inhibitor, Acetyl CoA Carboxylase inhibitor; AChE inhibitor, Acetylcholinesterase inhibitors; LSP(s), lifestyle product(s); nAChR competitive modulators, Nicotinic acetylcholine receptor competitive modulators; NAD(s), Non-antibiotic drug(s); NSAIDs, Non-steroidal anti-inflammatory drugs; PSII inhibitors, Photosystem II inhibitors; SDPS inhibitor, Solanesyl diphosphate synthase inhibitor; VLCFA inhibitors, Very-Long-Long-Chain Fatty Acid inhibitors.

### Gram-negative antibiotic dataset

The Gram-negative antibiotic dataset was predominantly derived from the published dataset curated by O’Shea and Moser (2008)^41^. Antibiotics were restricted to compounds ≤600 Da, consistent with the molecular-weight cut-off for Gram-negative antibiotics requiring porin-mediated uptake^41^. The final dataset comprised 119 compounds, with the number in each antibiotic class shown in Table 2. Additional information, including mechanism of action, is provided in Table S1.2.

**Table 2:** Gram-negative antibiotics evaluated in this study. Gram-negative antibiotics were sourced from O’Shea and Moser (2008)^41^ to use in the antibiotic dataset, unless an alternative reference is provided.

| **Class** | **Antibiotics** |
|---|---|
| **Aminoglycoside<br>(n = 10)** | Amikacin; arbekacin; dibekacin; gentamicin; isepamicin; kanamycin A; neomycin; netilmicin; paromomycin; sisomicin; streptomycin; tobramycin. |
| **Amphenicol<br>(n = 3)** | Chloramphenicol; florfenicol<sup>62</sup>; thiamphenicol<sup>63</sup>. |
| **β-lactam; Cephm<br>(n = 26)** | **Carbacephem**: Loracarbef.<br>**Cephalosporin:** Cefaclor; cefadroxil; cefamandole; cefazolin; cefdinir; cefditoren; cefepime; cefetamet; cefixime; cefmetazole; cefoperazone; cefotaxime; cefotetan; cefoxitin; cefpirome; cefpodoxime; cefprozil; ceftaroline; ceftazidime; ceftibuten; ceftizoxime; ceftobiprole; ceftriaxone; cefuroxime; cephalexin; cephalothin; cephradine. |
| **β-lactam; Penicillin<br>(n = 7)** | Amoxicillin; ampicillin; azlocillin; carbenicillin; mezlocillin; piperacillin; ticarcillin. |
| **β-lactam; Penem<br>(n = 10)** | **Penem:** Faropenem.<br>**Carbapenem:** Biapenem<sup>64</sup>; doripenem; ertapenem; imipenem; lenapenem<sup>65</sup>; meropenem; sulopenem<sup>66</sup>; tebipenem<sup>67</sup>; tomopenem. |
| **β-lactam; Monobactam<br>(n = 2)** | Aztreonam; tigemonam<sup>68</sup>. |
| **Diaminopyrimidine<br>(n = 4)** | Aditoprim<sup>69</sup>; iclaprim; tetroxoprim<sup>70</sup>; trimethoprim. |
| **Phosphonic acid<br>(n = 1)** | Fosfomycin |
| **Quinolone<br>(n = 25)** | **Fluroquinolone**: Ciprofloxacin; clinafloxacin; danofloxacin; delafloxacin; difloxacin; Dx-619; enoxacin; fleroxacin; garenoxacin; gatifloxacin; gemifloxacin; grepafloxacin; levofloxacin; lomefloxacin; moxifloxacin; nadifloxacin; norfloxacin; ofloxacin<sup>71</sup>; pefloxacin; rufloxacin; sitafloxacin; sparfloxacin; temafloxacin; trovafloxacin.<br>**Quinolone:** nalidixic acid |
| **Sulphonamide<br>(n = 19)** | Sulfabenzamide; sulfacetamide; sulfachlorpyridazine; sulfadiazine; sulfadimethoxine; sulfaguanidine; sulfamerazine; sulfameter; sulfamethazine; sulfamethizole; sulfamethoxazole; sulfamethoxypyridazine; sulfamonomethoxine; sulfanitran; sulfaphenazole; sulfapyridine; sulfaquinoxaline; sulfathiazole; sulfisoxazole. |
| **Tetracycline<br>(n = 12)** | Chlortetracycline; demeclocycline; doxycycline; eravacycline<sup>72</sup>; meclocycline; methacycline; minocycline; omadacycline; oxytetracycline; rolitetracycline<sup>73</sup>; tetracycline; tigecycline. |

### Calculation of physicochemical properties

R Statistical Software (v.4.4.2)^74^ was used for curation of the antibiotic and non-antibiotic physicochemical property datasets. Chemical information was extracted from PubChem^75^ using the package *webchem*^76^. PubChem Compound Identifiers were retrieved by compound name. The Compound Identifiers were then used to retrieve Canonical Simplified Molecular Input Line Entry System (SMILES) strings, molecular weights and Chemical Abstracts Service Registry Numbers. Chemical information extracted from PubChem is provided in Table S2.1. Predicted physicochemical properties were calculated using Chemicalize^77^, a web-based platform hosted by ChemAxon. Canonical SMILES strings from PubChem were used to create a bulk upload to the Chemicalize platform. The resulting SDF file containing predicted physiochemical properties and chemical identifiers, is provided in Table S2.2. This SDF file was imported into R using the package *ChemmineR*^78^. InChIKeys from Chemicalize were used to classify the chemical taxonomy of antibiotics and non-antibiotic chemical pollutants, including chemical kingdom, superclass, and class, using *classyfireR*^79^. Chemical taxonomies are provided in Table S2.3.

Lipophilicity was approximated using cLogP and cLogD₇.₄. cLogP represents the calculated partition coefficient for the neutral species, whereas cLogD₇. ₄ represents the calculated distribution coefficient at pH 7.4 and reflects the lipophilicity of all ionic microspecies present at that pH^80^. Compounds with cLogP or cLogD values below zero were considered relatively hydrophilic, whereas compounds with positive values were considered lipophilic or hydrophobic^81^. Chemicalize uses ChemAxon’s logP Plugin^82^ and logD Plugin^83^ to calculate these parameters based on the publication of Viswanadhan *et al.*^84^ and are calculated as follows:

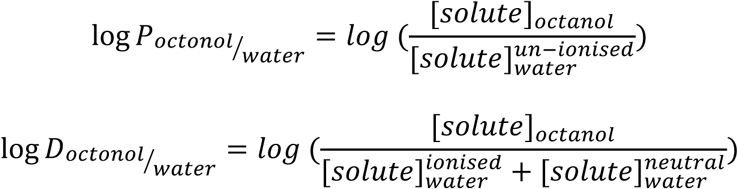

As Chemicalize bulk predictions returned cLogD values only at integer pH values, cLogD₇.₄ was derived by linear interpolation from cLogD₇ and cLogD₈ using:

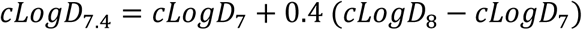

Chemicalize calculates Topological Polar Surface Area (TPSA) (Å^2^) and Van der Waals Surface Area (vdWSA) (Å^2^) using ChemAxon’s Polar Surface Area Plugin^85^ and Molecular Surface Area Plugin^86^, respectively. Estimation of TPSA and vdWSA is based on the method described in Ertl et. al.^87^ and Ferrara et. al^88^, respectively. Relative PSA was calculated using TSPA (Å^2^) and vdWSA (Å^2^) as described in O’Shea and Moser^41^:

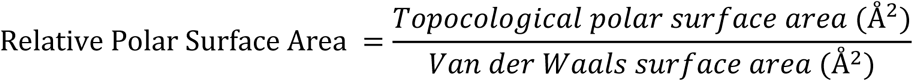

Ionisation at pH 7.4 was described using compound net charge, and the major microspecies were defined as the species present at the highest fractional abundance at pH 7.4. As these were not included in the Chemicalize bulk upload, these were manually transcribed for each compound from the Chemicalize web-based interface (Table S2.4). Chemicalize uses ChemAxon’s Isoelectric Point Plugin^89^ to calculate the net charge of a molecule as a function of pH, ChemAxon’s pKa Plugin^90^ to calculate the percentage distribution of the major microspecies as a function of pH.

Predicted properties associated with intracellular accumulation were obtained using eNTRyway (https://entryway.igb.illinois.edu), a web-based application that classifies compounds likely to accumulate in Gram-negative bacteria by calculating molecular properties and comparing them to a training set^44,59^. SMILES strings from Chemicalize were uploaded to eNTRyway as a batch calculation, which returned for each compound: molecular formula, molecular weight (Da), number of rotatable bonds, globularity score, plane-of-best-fit (PBF) score and an indicator for the presence of an ionisable nitrogen in a primary, secondary or tertiary amine. Further detail on how these parameters on the eNTRyway website are calculated can be found in Richter et. al. 2017^44^. The original eNTRyway output is provided in Table S2.5. For compounds ionised at pH 7.4 but lacking an amine, the presence of an ionisable nitrogen was assessed manually (Table S2.6).

The final dataset containing the compiled relevant physicochemical properties for antibiotics and pollutants evaluated in this study are found in Table S2.7 and S2.8 respectively. Two-dimensional chemical structures were drawn in Marvin for JavaScript^91^.

### Prioritisation Framework

To identify compounds with potential for uptake and/or accumulation within Gram-negative bacteria, we combined physicochemical properties associated with porin-mediated uptake with predictors of intracellular accumulation. Since outer membrane porins permit uptake of small hydrophilic compounds up to approximately 600 Da^39,46^ and porin-mediated permeation is favoured by cationic and zwitterionic compounds^45,46^, porin-favourable properties were defined as molecular weight ≤600 Da, hydrophilicity, cLogD₇. ₄ ≤0, and a major microspecies at pH 7.4 that was cationic or zwitterionic.

Predictors of intracellular accumulation were defined according to the eNTRy rules^44,59^, which predicts compounds likely to accumulate in Gram-negative bacteria as those containing an ionisable nitrogen, exhibiting low three-dimensionality (Globularity score ≤0.25) and having low flexibility (rotatable bond ≤5). (Table 3). For guanidinium-containing compounds, up to eight rotatable bonds were allowed, reflecting later findings that guanidiniums can show similar accumulation to primary amines and may retain accumulation capacity with up to eight rotatable bonds^49^.

**Table 3:** Properties associated with porin-mediated uptake and intracellular accumulation in Gram-negative bacteria.

|  |  |  |
|---|---|---|
| **Porin favourable properties**<br>(OmpF, OmpC and Orthologues) | Low molecular weight | ≤ 600 Da |
|  | Polar/hydrophilic | cLogD<sub>7</sub>. <sub>4</sub> ≤0 |
|  | Cations & zwitterions | Cationic & zwitterionic > anionic & neutral compounds |
| **eNTRy Rules<br>for Gram-negative Intracellular accumulation** | Presence of an ionisable **N**itrogen | For amines: primary > secondary > tertiary > quaternary |
|  | Low **T**hree-dimensionality | Globularity score ≤0.25 |
|  | **R**igidity | Rotatable bond count ≤5<br>(≤8 for guanidinium containing compounds) |

Based on these criteria, three physicochemical prioritisation groups were defined and applied to both datasets (Table 4). As compounds with molecular weight >600 Da had already been excluded during dataset curation, this filter was not reapplied during prioritisation. Compounds assigned to Priority Group 1 could also meet the criteria for Priority Group 2 if their major microspecies at pH 7.4 were cationic or zwitterionic. However, ranking was applied hierarchically; where a compound met both Group 1 and Group 2 criteria, it was prioritised as Group 1.

**Table 4:**
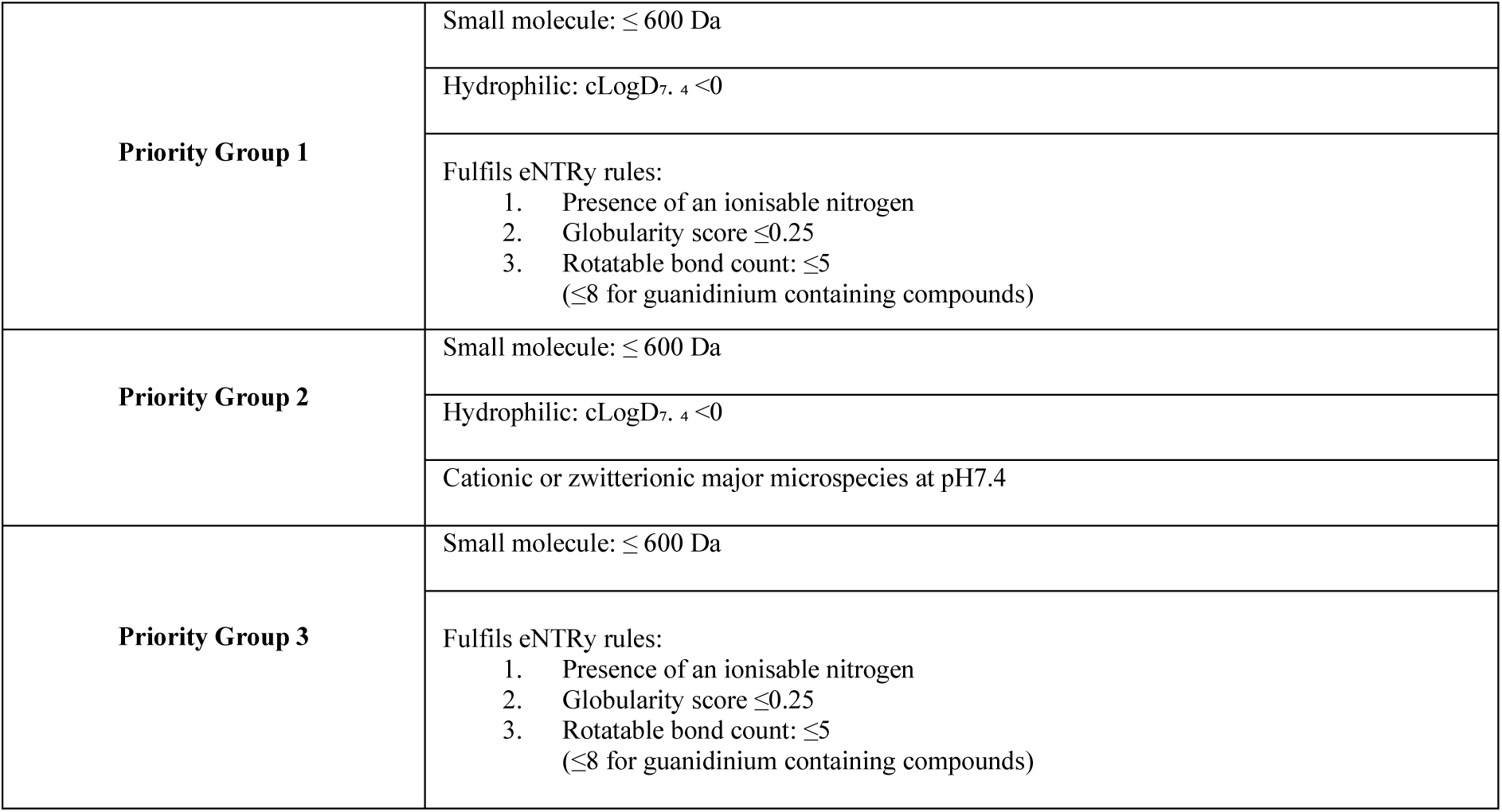
Physiochemical property groups for prioritisation framework.

Priority Group 1 comprised small hydrophilic compounds that met criteria for intracellular accumulation and properties favourable for both porin-mediated uptake and intracellular accumulation. Priority Group 2 comprised small hydrophilic compounds where major microspecies at pH 7.4 were cationic or zwitterionic. These compounds were considered to have properties consistent with favourable porin-mediated uptake, but not necessarily intracellular accumulation. Priority Group 3 comprised small compounds that met the eNTRy criteria for intracellular accumulation but were more lipophilic than typical antibiotics requiring porin-mediated uptake, defined as cLogD₇. ₄ >0. Although accumulation studies do not directly correlate with porin permeability, the enhanced accumulation resulting from the addition of a primary amine is relative to the intrinsic negative electrostatic potential within porins^46^. Hence, these compounds may still be taken up by porins, particularly in the case of primary amine containing compounds.

### Principal component analysis and permutational multivariate analysis of variance

To visualise pollutants relative to Gram-negative antibiotics in multivariate property space, we conducted principal component analysis (PCA). As compounds were already restricted to ≤600 Da, we focused on variation in eight physicochemical descriptors: hydrogen bond donor count, hydrogen bond acceptor count, cLogD₇. ₄, cLogP, relative PSA, rotatable bond count, globularity score and net charge at pH 7.4. These represented size, hydrogen bonding, polarity and hydrophobicity, three-dimensional shape, conformational flexibility and ionisation, reflecting requirements for porin-mediated uptake and intracellular accumulation.

All statistical analyses relating to PCA and permutational multivariate analysis of variance (PERMANOVA) were performed in Rv.4.5.1^92^. PCA was carried out using *vegan::rda*^93^, with descriptors mean-centred and scaled to contribute comparably. Site scores, representing the coordinates of pollutants and Gram-negative antibiotics in ordination space, were extracted to plot relevant principal components. Graphics were produced using *ggplot2*^94^, *ggrepel*^95^, *ggnewscale*^96^ and *ggtext*^97^, with colour palettes from *MetBrewer*^98^.

PERMANOVA was conducted using the same eight physicochemical descriptors to assess whether compounds differed in multivariate property space according to compound class and prioritisation group. Compounds were grouped by priority group, and compound type (pollutant or Gram-negative antibiotic), resulting in eight Group-Type categories (e.g. Group 1 Antibiotic, Group 1 Pollutant). Euclidean distance matrices were calculated from scaled physicochemical variables. Pairwise differences between Group-Type categories were assessed using PERMANOVA with 10,000 permutations, *pairwiseAdonis::pairwise.adonis2*^99^, allowing comparison of antibiotics and pollutants within the same prioritisation group. Permutation p-values were adjusted using the Benjamini–Hochberg false discovery rate correction^100^.

As PERMANOVA can be influenced by differences in within-group dispersion^101^, homogeneity of multivariate dispersion was assessed using *vegan::betadisper*^93^. Dispersion was calculated as the distance of each compound to the centroid of its Group-Type category. Differences in mean dispersion between groups were tested using permutation tests with 10,000 permutations, and pairwise dispersion p-values were adjusted using the Benjamini–Hochberg correction^100^.

## Results and Discussion

### Prioritised Pollutants

In this study, we present an *a priori* prioritisation approach that could offer a practical starting point for researchers selecting compounds for experimental investigation of AMR co-selection potential, using physicochemical properties associated with porin-mediated uptake^37,41,46,56–58^ and intracellular accumulation in Gram–negative bacteria^44,49,59^. We hypothesise that pollutants capable of crossing the outer membrane and/or accumulating in bacteria may be more likely to possess antimicrobial activity and exert selective pressure and should be prioritised for future experimental investigation. Overall, 18 of 100 non-antibiotic compounds assessed within the prioritisation framework met Group 1 (n=7), Group 2 (n=4) or Group 3 (n=7) criteria (Table 5), the majority of which were non-antibiotic drugs and/or metabolites (n = 17/18), with over half of these being psychoactive non-antibiotic drugs (n = 10/18). Of the 18 compounds prioritised, 14 already have some evidence of microbial effects (detailed below).

**Table 5.** Physicochemical properties of prioritised non-antibiotic pollutants and if they have been implicated in co-selection (*); adjuvant activity (#); antimicrobial activity (Z); effects on community composition (X).

| **Priority Group** | **Name** | **Description** | **MW (Da)** | **Rel PSA** | **HBD** | **HBA** | **RB** | **Glob** | **clogP** | **clogD<sub>7.4</sub>** | ***spp*<sub>7.4</sub>** | **Net charge<sub>7.4</sub>** | **Ionisable Nitrogen** |
|---|---|---|---|---|---|---|---|---|---|---|---|---|---|
| **1** | **Amphetamine<sup>X</sup>** | NAD; CNS stimulant; psychoactive | 135 | 11% | 1 | 1 | 2 | 0.12 | 1.8 | -0.64 | Cation | +1 | Primary amine |
|  | **Methylamine<sup>Z</sup>** | Industrial chemical; industrial feedstock; natural product | 31 | 34% | 1 | 1 | 0 | 0.23 | -0.63 | -3.09 | Cation | +1 | Primary amine |
|  | **Sitagliptin<sup>Z</sup>** | NAD; antidiabetic drug | 407 | 16% | 1 | 4 | 5 | 0.06 | 1.26 | -0.04 | Cation | +0.95 | Primary amine |
|  | **Metformin\*<sup>Z#X</sup>** | NAD; antidiabetic drug | 129 | 43% | 4 | 5 | 0 | 0.12 | -0.92 | -5.56 | Cation | +2 | Biguanide |
|  | **Guanylurea\*<sup>X</sup>** | Metabolite; metformin metabolite | 102 | 78% | 4 | 3 | 0 | 0.01 | -1.78 | -3.76 | Cation | +1 | Carbamoyl guanidine |
|  | **Benzoylecgonine** | Metabolite; cocaine metabolite | 289 | 16% | 1 | 4 | 4 | 0.15 | -0.59 | -0.61 | Zwitterion | -0.02 | Tertiary amine |
|  | **Codeine** | NAD; analgesic; opioid; psychoactive | 299 | 10% | 1 | 4 | 1 | 0.24 | 1.34 | -0.16 | Cation | +0.97 | Tertiary amine |
| **2** | **Gabapentin<sup>#</sup>** | NAD; antiepileptic; psychoactive | 171 | 21% | 2 | 3 | 3 | 0.35 | -1.27 | -1.27 | Zwitterion | 0 | Primary amine |
|  | **Atenolol<sup>Z</sup>** | NAD; antihypertensive; β-blocker | 266 | 19% | 3 | 4 | 8 | 0.06 | 0.43 | -1.42 | Cation | +0.99 | Secondary amine |
|  | **Sotalol** | NAD; antihypertensive; β-blocker | 272 | 18% | 3 | 4 | 6 | 0.09 | -0.84 | -1.98 | Cation | +0.95 | Secondary amine |
|  | **Morphine** | NAD; analgesic; opioid; psychoactive | 285 | 14% | 2 | 4 | 0 | 0.33 | 0.72 | -0.33 | Cation | +0.94 | Tertiary amine |
| **3** | **Ketamine<sup>Z</sup>** | NAD; anaesthetic; antidepressant; psychoactive | 237 | 8% | 1 | 2 | 2 | 0.18 | 3.35 | 3.04 | Neutral | +0.44 | Secondary amine |
|  | **Sertraline<sup>Z#</sup>** | NAD; antidepressant; SSRI; psychoactive | 305 | 3% | 1 | 1 | 2 | 0.25 | 5.15 | 3.03 | Cation | +0.99 | Secondary amine |
|  | **Lidocaine<sup>Z</sup>** | NAD; anaesthetic; local anaesthetic | 234 | 8% | 1 | 2 | 5 | 0.08 | 2.84 | 2.27 | Cation | +0.69 | Tertiary amine |
|  | **Cocaine<sup>Z</sup>** | NAD; anaesthetic; CNS stimulant; psychoactive | 303 | 12% | 0 | 3 | 5 | 0.22 | 2.28 | 0.72 | Cation | +0.97 | Tertiary amine |
|  | **Venlafaxine<sup>Z</sup>** | NAD; antidepressant; SNRI; psychoactive | 277 | 7% | 1 | 3 | 5 | 0.19 | 2.74 | 1.12 | Cation | +0.98 | Tertiary amine |
|  | **Citalopram<sup>Z#</sup>** | NAD; antidepressant; SSRI; psychoactive | 324 | 7% | 0 | 3 | 5 | 0.18 | 3.76 | 0.94 | Cation | +1 | Tertiary amine |
|  | **Amitriptyline<sup>Z#</sup>** | NAD; antidepressant; TCA; psychoactive | 277 | 1% | 0 | 1 | 3 | 0.15 | 4.81 | 3.14 | Cation | +0.98 | Tertiary amine |

**Chemical structures** associated with prioritised non-antibiotic pollutants are presented in Tables S3.4-S3.8. **Abbreviations:** Charge7.4, net charge at pH 7.4; cLogD7.4, calculated logD at pH 7.4; cLogP, calculated logP of the unionised compound; CNS, central nervous system; Glob, globularity score; HBA, hydrogen-bond acceptor count; HBD, hydrogen-bond donor count; MW, molecular weight; NAD, non-antibiotic drug; RB, rotatable bond count; Rel PSA, relative polar surface area (%); SNRI, serotonin–norepinephrine reuptake inhibitor; spp7.4, major chemical species at pH 7.4; % spp7.4, percentage abundance of the major chemical species at pH 7.4; SSRI, selective serotonin reuptake inhibitor; TCA, tricyclic antidepressant.

### Priority Group 1

Seven non-antibiotic pollutants met Priority Group 1 criteria, indicating properties favourable for both porin-mediated uptake and intracellular accumulation: methylamine, amphetamine, sitagliptin, benzoylecgonine, codeine, metformin and guanylurea (Table 5). Three of these compounds: methylamine, amphetamine and sitagliptin contained primary amines, which are demonstrated to have superior accumulation capacity compared to secondary and tertiary amines^44^. Metformin contains a biguanide functional group, which is composed of two guanidiniums linked by a common nitrogen^102^ and guanylurea contained an ionisable nitrogen in the form of carbamoylguanidine^103^. Guanidinium-containing compounds meeting eNTRy rules are reported to have an accumulation capacity like that of primary amine containing compounds^49^.

### Priority Group 2

4 pollutants fulfilled the physicochemical criteria for Priority Group 2: sotalol, atenolol, gabapentin and morphine (Table 5), indicating properties favourable for porin-mediated uptake but not intracellular accumulation. All Group 2 pollutants were cationic at pH 7.4, except for gabapentin, which was zwitterionic.

### Priority Group 3

Seven pollutants met Priority Group 3 criteria: amitriptyline, cocaine, citalopram, ketamine, lidocaine, sertraline and venlafaxine (Table 5). These compounds met criteria for intracellular accumulation but were more lipophilic than typical candidates for porin-mediated entry, with cLogD₇. ₄ >0 and did not contain primary amines, which are associated with enhanced porin mediated uptake independent of cLogD₇.₄. Ketamine and sertraline contained secondary amines, while the remaining pollutants contained tertiary amines. All Group 3 pollutants except lidocaine were psychoactive non-antibiotic drugs.

### Antibiotics in Priority Group 1

Of the 119 Gram-negative antibiotics accessed, 35 met Priority Group 1 criteria. (Table S3.1). These comprised 16 fluoroquinolones (ciprofloxacin, clinafloxacin, danofloxacin, Dx-619, enoxacin, fleroxacin, gatifloxacin, gemifloxacin, levofloxacin, lomefloxacin, moxifloxacin, norfloxacin, ofloxacin, pefloxacin, rufloxacin and sitafloxacin), 10 tetracyclines (chlortetracycline, demeclocycline, doxycycline, eravacycline, meclocycline, methacycline, minocycline, oxytetracycline, rolitetracycline and tetracycline), 6 cephms (cefaclor, cefadroxil, cefalexin, cefprozil, cefradine, and loracarbef), two penicillins (amoxicillin and ampicillin) and one penem (biapenem).

### Antibiotics in Priority Group 2

17 antibiotics fulfilled Priority Group 2 criteria (Table S3.2), including all 10 aminoglycosides assessed (amikacin, arbekacin, dibekacin, gentamicin, isepamicin, kanamycin A, netilmicin, sisomicin, streptomycin and tobramycin), 5 penems (doripenem, imipenem, lenapenem, meropenem and tomopenem) and two cephms (cefepime and cefpirome).

### Antibiotics in Priority Group 3

Six antibiotics met Priority Group 3 criteria (Table S3.3), all of which were fluoroquinolones (difloxacin, garenoxacin, grepafloxacin, sparfloxacin, temafloxacin and trovafloxacin). These compounds met the eNTRy criteria for intracellular accumulation but were more lipophilic than fluoroquinolones assigned to Priority Group 1 (clogD_7.4_ >0).

### Antibiotics not assigned to a Priority Group

Several antibiotics from classes represented within Priority Group 1 and Group 2 did not meet criteria for any group. Omadacycline and tigecycline (2 of the 10 tetracyclines) exceeded the low-flexibility cut-off, each having seven rotatable bonds (Table S2.7). Ceftobiprole and ceftazidime (2 of 26 cephms) met all but one Priority Group 1 criterion due to their high flexibility, with 8 and 6 rotatable bonds respectively, and were excluded from Priority Group 2 criteria because their major microspecies were anionic (Table S2.7). Ertapenem (a penem) met all but one Priority Group 1 criterion, but exceeded the low-flexibility cut-off, possessing 7 rotatable bonds, The remaining 16 cephms, 5 penicillins, 3 penems and 2 fluoroquinolones (delafloxacin and nadifloxacin) lacked an ionisable nitrogen and therefore did not meet any Priority Group criteria (Table S2.7).

### Evidence for microbial and AMR-relevant effects

Concentrations at which prioritised non-antibiotic pollutants are reported to have microbial effects (demonstrated co-selection, used as adjuvants, antimicrobial activity or effects on community composition) are shown in Table 6. Several non-antibiotic pollutants identified as meeting Priority Group 1 criteria, including amphetamine, sitagliptin, metformin and guanylurea, have reported microbial effects following exposure. Notably, both metformin and guanylurea have been reported to alter microbial community composition and ARG abundance in anaerobic sludge communities at an environmentally relevant concentration of 0.1 µg/mL^104^. Metformin has been used as an adjuvant to reduce the MIC of antibiotics that also meet Group 1 criteria, including ampicillin, doxycycline and levofloxacin^105,106^(Table S3.1). Additionally, metformin alone reduces the growth of complex bacterial communities at environmentally relevant concentrations^32^, and acts synergistically with ciprofloxacin, another antibiotic meeting Group 1 criteria, by decreasing the selective concentration of the antibiotic from 0.04 μg/mL to 0.01 μg/L^107^, despite not being selective on its own at environmental concentrations^32^. Other Group 1 non-antibiotic pollutants have reported growth-inhibitory effects, although at higher concentrations. Sitagliptin, another antidiabetic drug, has been shown to reduce the growth of the Gram-negative bacteria, *Serratia marcescens*^108^ and *P. aeruginosa*^109,110^. The reported MICs of sitagliptin against these bacteria range from 10,000 µg/mL to 16,000 µg/mL^108–110^. Methylamine is also reported to inhibit the growth of Gram-negative bacteria, with inhibitory concentrations against *Burkholderia cepacia* complex strains ranging from 10–20 mM, and 35 mM for *E. coli*^111^. Exposure to amphetamine at an environmentally relevant concentration of 0.001 µg/mL has been reported to alter the bacterial community composition of riverine microbial communities^112^.

**Table 6:** Evidence for microbial and AMR-relevant effects of prioritised non-antibiotic pollutants.

| **Group** | **Name** | **Microbial Effect** | **Microbial *spp*.** | **Effect conc. (µg/mL)** | **REF** |
|---|---|---|---|---|---|
| 1 | **Amphetamine** | Community composition | Riverine community | 0.001 | <sup>112</sup> |
| 1 | **Guanylurea** | Community composition & ARG abundance | Anaerobic sludge community | 0.1 | <sup>104</sup> |
| 1 | **Metformin** | MIC | *P. aeruginosa* | 64.58 | <sup>105</sup> |
|  |  | Reduction in MIC of levofloxacin, chloramphenicol, ampicillin, & doxycycline in mixture | *P. aeruginosa* | 64.58 | <sup>105</sup> |
|  |  | Reduction in MIC of tetracycline, doxycycline, chlortetracycline, oxytetracycline, minocycline in mixture | *E. coli* | 5,000 | <sup>106</sup> |
|  |  | Community composition & ARG abundance | Anaerobic sludge community | 0.1 | <sup>104</sup> |
|  |  | Reduction in growth | Influent sewage community | 0.026 | <sup>32</sup> |
|  |  | Reduction of MSC for ciprofloxacin | Influent sewage community | 0.026 | <sup>107</sup> |
| 1 | **Methylamine** | MIC | *B. cepacia complex* strains | 310.6 | <sup>111</sup> |
|  |  |  | *E. coli* | 1,087.1 | <sup>111</sup> |
| 1 | **Sitagliptin** | MIC | *S. marcescens* | 10,000 | *<sup>108</sup>* |
|  |  |  | *P. aeruginosa* | 10,000 | *<sup>109</sup>* |
|  |  |  | *P. aeruginosa* | 16,000 | *<sup>110</sup>* |
| 1 | **Benzoylecgonine** | No inhibition | *Neisseria gonorrhoeae* | 0.001 -4.0 | *<sup>128</sup>* |
| 2 | **Atenolol** | MIC | *S. typhimurium, E. coli* | 2,000 | <sup>115</sup> |
| 2 | **Morphine** | No inhibition | *E. coli, P. aeruginosa* | 1 - 2 | <sup>127</sup> |
| 2 | **Gabapentin** | No inhibition | *E. coli* | 3,200 | <sup>113</sup> |
|  | **Gabapentin** | Reduction in MIC of meropenem & ciprofloxacin | *E. coli* | 3.42 | <sup>114</sup> |
| 3 | **Amitriptyline** | MIC | *E. coli* | 88.77 | <sup>116</sup> |
|  |  |  | *A. baumannii* | 25 | <sup>19</sup> |
|  |  | Resistance to gentamicin, and ciprofloxacin | *A. baumannii* | 2.5 – 10 | <sup>19</sup> |
|  |  | Resistance to imipenem | *A. baumannii* | 10 | <sup>19</sup> |
|  |  | Synergy for bactericidal activity with polymyxin B | *A. baumannii* | 4 | <sup>126</sup> |
|  |  |  | *E. coli, P. aeruginosa* | 8 | <sup>126</sup> |
|  |  |  | *K. pneumoniae* | 16 | <sup>126</sup> |
| 3 | **Citalopram** | MIC | *E. coli, P. aeruginosa* | 800 | <sup>117</sup> |
|  |  | Synergy for bactericidal activity with polymyxin B | *A. baumannii* | 500 | <sup>126</sup> |
|  |  |  | *E. coli* | 2,000 | <sup>126</sup> |
|  |  |  | *K. pneumoniae* | 16,000 | <sup>126</sup> |
| 3 | **Cocaine** | No inhibition | *Neisseria gonorrhoeae* | 0.001 -4.0 | *<sup>128</sup>* |
|  |  | MIC | *P. aeruginosa* | 20,000 | <sup>118</sup> |
|  |  |  | *Enterobacter cloacae, K. pneumoniae* | 5,000 | <sup>118</sup> |
|  |  |  | *Moraxella catarrhalis* | 2,500 | <sup>118</sup> |
|  |  |  | *Haemophilus influenzae* | 1,200 | <sup>118</sup> |
| 3 | **Ketamine** | MIC | *E. coli* | 2,000 | <sup>123</sup> |
|  |  |  | *E. coli, P. aeruginosa* | 312.5 | <sup>124</sup> |
| 3 | **Lidocaine** | Neither stimulatory nor inhibitory effects on bacterial growth | *E. coli, P. aeruginosa* | 4 – 10 | <sup>127</sup> |
|  |  | MIC – 1,219 clinical bacterial isolates, including 23 Gram-negative species all of which except *P. aeruginosa* were inhibited |  | 20,000 | <sup>119</sup> |
|  |  |  |  | 10,000 | <sup>119</sup> |
|  |  |  |  | 10,000 – 20,000 | <sup>119</sup> |
|  |  |  |  | 5,000– 20,000 | <sup>119</sup> |
|  |  |  |  | 5,000 -10,000 | <sup>119</sup> |
|  |  |  |  | 5,000 | <sup>119</sup> |
|  |  |  |  | 1,000– 5,000 | <sup>119</sup> |
|  |  |  |  | 1,000– 5,000 | <sup>119</sup> |
|  |  | MIC -311 bacterial strains from 52<br>different species, including 24 oral and 4 non-oral gram-negative species, here we report the non-oral results | *S. marcescens, K. pneumoniae, E. coli* | 8,000 | <sup>120</sup> |
|  |  | MIC | *E coli* | 5,000 | <sup>121</sup> |
|  |  |  | *E coli* | 5,000 | <sup>122</sup> |
|  |  |  | *P. aeruginosa* | 40,000 | <sup>118</sup> |
|  |  |  | *Enterobacter cloacae, K. pneumoniae* | 20,000 | <sup>118</sup> |
|  |  |  | *Moraxella catarrhalis* | 5,000 | <sup>118</sup> |
|  |  |  | *Haemophilus influenzae* | 2,500 | <sup>118</sup> |
| 3 | **Sertraline** | MIC | *E. coli* | 40 | <sup>18</sup> |
|  |  |  | *P. aeruginosa* | 60 | <sup>18</sup> |
|  |  |  | *A. baumannii* | 6.25 – 25 | <sup>19</sup> |
|  |  | Promote transformation of extracellular ARG-containing plasmid | *Acinetobacter baylyi* | 0.01 | <sup>20</sup> |
|  |  | Increase in membrane permeability | *A. baylyi* | 0.1 | <sup>20</sup> |
|  |  | Increase in reactive oxygen species generation | *A. baylyi* | 1 | <sup>20</sup> |
|  |  | Resistance to gentamicin, and ciprofloxacin | *A. baumannii* | 1.5 – 5 | <sup>19</sup> |
|  |  | Resistance to imipenem | *A. baumannii* | 5 | <sup>19</sup> |
|  |  | Resistance against chloramphenicol | *E. coli* | 0.1 | <sup>125</sup> |
|  |  | Resistance against amoxicillin and ciprofloxacin | *E. coli* | 10 | <sup>125</sup> |
|  |  | Synergy for bactericidal activity with polymyxin B | *P. aeruginosa* | 2 | <sup>126</sup> |
|  |  |  | *K. pneumoniae* | 2 | <sup>126</sup> |
|  |  | Resistance against doxycycline, ciprofloxacin, carbenicillin, sulfamonomethoxine, erythromycin | *E. coli* | 11.86 | <sup>129</sup> |
| 3 | **Venlafaxine** | MIC | *P. aeruginosa* | 800 | <sup>117</sup> |

The antiepileptic drug gabapentin, which we identified as meeting Priority Group 2 criteria, has not been reported to have an inhibitory effect against *E. coli* at concentrations tested up to 3200 μg/mL^113^. However, it has also been identified as a compound capable of potentiating antibiotic activity against Gram-negative bacteria and significantly reduced the growth of drug-resistant *E. coli* when combined with meropenem or ciprofloxacin below their typical MICs^114^. Like gabapentin, meropenem and ciprofloxacin also fulfil the criteria for Group 2. Atenolol, another Group 2 pollutant, has been reported to inhibit the growth of *E. coli* and *Salmonella typhimurium* at 2000 µg/mL ^115^.

Several Priority Group 3 compounds, amitriptyline^19,116^, citalopram^117^, cocaine^118^, lidocaine^118–122^, venlafaxine^117^, sertraline^18,19^ and ketamine^123,124^ are reported to have antimicrobial activity against Gram-negative bacteria. Furthermore, some Group 3 non-antibiotic pollutants have been implicated in AMR-relevant outcomes. Prolonged exposure to 0.1 µg/mL sertraline induces resistance to chloramphenicol and tetracycline, while exposure to 10 µg/mL increases resistance to amoxicillin and ciprofloxacin in *E. coli*^125^. Amitriptyline also induces resistance to ampicillin, chloramphenicol, and ciprofloxacin in *E. coli*^116^. Synergy has also been reported between polymyxin B and amitriptyline, and citalopram and sertraline, leading to increased killing activity against Gram-negative bacteria including *A. baumannii*, *E. coli* and *K. pneumoniae*, across concentrations ranging from 0.5 µg/mL to 16 µg/mL^126^.

Similarly, prolonged exposure to sertraline and amitriptyline is reported to induce phenotypic resistance to gentamicin, imipenem, and ciprofloxacin^19^. Phenotypic resistance to ciprofloxacin and imipenem emerged after five consecutive days of sertraline exposure at 5 μg/mL, and at 1.25 μg/mL for gentamicin, while amitriptyline induced resistance to ciprofloxacin and imipenem at 10 μg/mL and 5 μg/mL, respectively^19^. Isolates that developed imipenem resistance following exposure to either sertraline or amitriptyline exhibited reduced expression of the *ompA* gene^19^. Sertraline has additionally been reported to promote the transformation ratios of ARG-carrying plasmid pWH1266 into *Acinetobacter baylyi* at concentrations as low as 0.01 µg/mL with concentrations of 0.1 µg/mL and 1 µg/mL increasing membrane permeability and the generation of reactive oxygen species respectively^20^.

Evidence is limited for some prioritised compounds, for example, morphine met the criteria for Priority Group 2, but concentrations of 1 µg/mL and 2 µg/mL had no reported effects on the growth of *E. coli* or *P. aeruginosa*^127^. However, to our knowledge, no studies have investigated whether morphine has the capacity to potentiate antibiotic activity in a manner like that reported for gabapentin, or into its capacity to co-select for AMR. Further, only two bacterial species were tested, so wider community-level effects cannot be discounted.

While the non-antibiotics drugs and metabolites: sertraline, amitriptyline, citalopram, metformin and guanylurea have been identified as compounds that may promote resistance development *in vitro,* evidence remains sparse for others, including Group 1 compounds such as codeine, amphetamine, and benzoylecgonine, Group 2 compounds such as sotalol, atenolol and gabapentin and Group 3 compounds such as cocaine and ketamine.

### Environmental occurrence and relevance

The environmental relevance of these prioritised non-antibiotic pollutants depends not only on their physicochemical properties and reported microbial effects, but also on their occurrence in aquatic environments. Examples of MECs for each prioritised non-antibiotic pollutant in surface waters and/or effluents are provided in Table 7.

**Table 7:** Measured Environmental Concentrations (MECs) of Prioritised Non-antibiotic Pollutants.

| **Group** | **Name** | **Matrix** | **Country** | **Det. Freq** | **Max<br>(ng/L)** | **Min<br>(ng/L)** | **Mean<br>(ng/L)** | **REFs** |
|---|---|---|---|---|---|---|---|---|
| **1** | **Amphetamine** | Effluent- Hospital | Slovakia | - | 30 | < 4.5 | - | <sup>130</sup> |
|  |  | Effluent- Municipal | UK | - | 24.4 | - | 7.7 | <sup>131</sup> |
|  |  | Surface water- River | UK | - | 4.3 | - | 3.3 | <sup>131</sup> |
|  |  |  | USA | 50% | 630 | 3 | - | <sup>112</sup> |
| **1** | **Benzoylecgonine** | Effluent- Hospital | Slovakia | - | 32 | <5.2 | - | <sup>130</sup> |
|  |  | Effluent- Municipal | UK | - | 293.3 | - | 115.9 | <sup>131</sup> |
|  |  |  | UK | - | - | - | 7,998.3 | <sup>132</sup> |
|  |  | Surface water- River | UK | - | - | - | 538.3 | <sup>132</sup> |
|  |  |  | UK | - | 52.5 | - | 26.8 | <sup>131</sup> |
| **1** | **Codeine** | Effluent- Hospital | Slovakia | - | 170 | 20 | - | <sup>130</sup> |
|  |  | Effluent- Municipal | UK | - | 1,206.2 | - | 436.9 | <sup>131</sup> |
|  |  |  | UK | - | - | - | 24,883.3 | <sup>132</sup> |
|  |  | Effluent- Pharmaceutical | Canada | - | 49,200 | 4,050 | 18,420 | <sup>133</sup> |
|  |  | Surface water – River | UK | - | - | - | 988.3 | <sup>132</sup> |
|  |  |  | Canada | - | 3,260 | 925 | - | <sup>133</sup> |
|  |  |  | UK | - | 341.7 | - | 128.2 | <sup>131</sup> |
|  |  |  | Global (104 countries) | 15% | - | - | 109 | <sup>134</sup> |
| **1** | **Guanylurea** | Surface water – River | Germany | - | 4502 | 3,723 | 4,209 | <sup>135</sup> |
|  |  |  | Germany | - | 222,000 | 85,000 | 153,000 | <sup>136</sup> |
| **1** | **Metformin** | Surface water – River | Germany | - | 470 | 67 | 192.6 | <sup>135</sup> |
|  |  |  | Nigeria | - | 1,180,000 | 100 | - | <sup>137</sup> |
|  |  |  | Germany | - | 1,660 | 550 | 1,000 | <sup>136</sup> |
|  |  |  | Global (104 countries) | 62% | - | - | 2,360 | <sup>134</sup> |
| **1** | **Methylamine** | Literature review: rivers, lakes, wetlands | Germany; Turkey; Iran; China; Norway | - | 48,000 | 0.2 | - | <sup>138</sup> |
| **1** | **Sitagliptin** | Surface water – River | Global (104 countries) | 30% | - | - | 184 | <sup>134</sup> |
|  |  |  | Germany | - | 7,690 | 1,630 | 5,090 | <sup>136</sup> |
| **2** | **Atenolol** | Effluent- Hospital | Slovakia | - | 11,700 | 6 | - | <sup>130</sup> |
|  |  | Surface water- River | Global (104 countries) | 31% | - | - | 147 | <sup>134</sup> |
| **2** | **Gabapentin** | Effluent- Hospital | USA | - | - | - | 80,830 | <sup>139</sup> |
|  |  | Effluent- Municipal | USA | - | - | - | 19,480 | <sup>139</sup> |
|  |  | Surface water- River | Global (104 countries) | 40% | - | - | 484 | <sup>134</sup> |
| **2** | **Morphine** | Effluent- Municipal | UK | - | 243.8 | - | 130.7 | <sup>131</sup> |
|  |  | Surface water- River | UK | - | 35.8 | - | 35.8 | <sup>131</sup> |
| **2** | **Sotalol** | Effluent- Municipal | UK | - | - | - | 97,220 | <sup>132</sup> |
|  |  | Surface water- River | UK | - | - | - | 6,198.3 | <sup>132</sup> |
|  |  |  | Germany | - | 300 | 130 | 230 | <sup>136</sup> |
| **3** | **Amitriptyline** | Effluent- Municipal | UK | - | 222.7 | - | 129.8 | <sup>131</sup> |
|  |  | Surface water- River | UK | - | 71.6 | - | 29.5 | <sup>131</sup> |
|  |  |  | Global (104 countries) | 8% | - | - | 12.8 | <sup>134</sup> |
| **3** | **Citalopram** | Effluent- Hospital | Slovakia | - | 1,320 | 55 | - | <sup>130</sup> |
|  |  | Effluent- Municipal | UK | - |  | - | 6,176.7 | <sup>132</sup> |
|  |  | Surface water- River | Global (104 countries) | 15% | - | - | 39.3 | <sup>134</sup> |
|  |  |  | UK | - | - | - | 826.7 | <sup>132</sup> |
|  |  |  | Portugal | 33% | 67.9 | <MQL | - | <sup>140</sup> |
| **3** | **Cocaine** | Effluent- Hospital | Slovakia | - | 14 | <4.1 | - | <sup>130</sup> |
|  |  | Effluent- Municipal | UK | - | 65.2 | - | 29.2 | <sup>131</sup> |
|  |  |  | UK | - | - | - | 1,698.3 | <sup>132</sup> |
|  |  | Surface water- River | UK | - | 14 | - | 6 | <sup>131</sup> |
| **3** | **Ketamine** | Effluent- Hospital | Slovakia | - | <14 | < 4.2 | - | <sup>130</sup> |
|  |  | Effluent- Municipal | UK | - | 228.4 | - | 129.6 | <sup>131</sup> |
|  |  |  | UK | - | - | - | 3,026.7 | <sup>132</sup> |
|  |  | Surface water- River | UK | - | 51 | - | 21.3 | <sup>131</sup> |
|  |  |  | UK | - | - | - | 148.3 | <sup>132</sup> |
| **3** | **Lidocaine** | Effluent- Hospital | USA | - | - | - | 1,850 | <sup>139</sup> |
|  |  | Effluent- Municipal | USA | - | - | - | 710 | <sup>139</sup> |
|  |  | Surface water- River | Global (104 countries) | 37% | - | - | 61.1 | <sup>134</sup> |
| **3** | **Sertraline** | Effluent- Pharmaceutical | Canada | - | 5,100 | 281 | 2,026 | <sup>133</sup> |
|  |  | Surface water- River | Portugal | 17% | 5.4 | - | - | <sup>140</sup> |
| **3** | **Venlafaxine** | Effluent- Hospital | Slovakia | - | 2,440 | 200 | - | <sup>130</sup> |
|  |  | Effluent- Municipal | UK | - | 269.6 | - | 187.5 | <sup>131</sup> |
|  |  | Surface water- River | Germany | - | 740 | 290 | 490 | <sup>136</sup> |
|  |  |  | UK | - | 71.6 | - | 35.1 | <sup>131</sup> |
|  |  |  | Global (104 countries) | 16% | - | - | 66.2 | <sup>134</sup> |
|  |  |  | Portugal | 33% | 641 | 235 | - | <sup>140</sup> |

**Abbreviations:** Det. Freq, detection frequency; Max conc, maximum concentration; Mean conc, mean concentration; Min conc, minimum concentration; MQL, method quantification limit; REF, reference.

The Priority Group 1 compounds, metformin and its transformation product guanylurea, are included on the European Commission Water Framework Directive Watch List^141^ of substances for surface water monitoring, in the 2022 and 2025 iterations^142,143^. In a study of riverine surface waters across 104 countries, metformin was detected in approximately 62% of samples, with a mean concentration of 2360 ng/L^134^. Extreme river concentrations have also been reported for both compounds; for example, approximately 1,180,000 ng/L for metformin^137^ and 222,000 ng/L for guanylurea^136^. This is particularly relevant given the literature which implicates the parent metformin, and metabolite guanylurea, in selection at environmentally relevant concentrations, for example at 100,000 ng/L^104^.

Other Group 1 compounds with reported microbial effects are also detected in aquatic environments, although generally at lower concentrations. Sitagliptin is detected in the environment at lower concentrations than metformin, with a detection rate of ∼30% and a mean concentration of 184 ng/L reported in riverine surface waters across 104 countries^134^. Another study of riverine waters reports maximum concentrations of sitagliptin up to 7,690 ng/L with an average concentration of 5,090 ng/L^136^. Amphetamine has been detected up to 30 ng/L in hospital effluents^130^, <20 ng/L in municipal effluents and receiving waters^144^, with higher concentrations reported in some riverine surface waters (3.7–630 ng/L)^112^.

Similarly, Group 2 compounds with reported microbial effects are also commonly detected in aquatic environments. Gabapentin had a global mean river concentration of 484 ng/L, a detection rate of ∼40%, and a maximum concentration of 13,400 ng/L^134^, while atenolol is reported to have a global mean concentration of 147 ng/L and a detection rate of ∼31%^134^. MECs for Group 3 compounds, however, are generally lower. For example, reported mean river concentrations across 104 countries are 12.8 ng/L for amitriptyline and 39.3 ng/L for citalopram^134^, while sertraline has been reported at concentrations up to 5.4 ng/L^140^. However, higher concentrations are found in effluents, particularly those associated with pharmaceutical manufacturing, for example concentrations up to 5100 ng/L^133^.

Although the MECs reported for many of the prioritised non-antibiotic pollutants are considerably lower than the reported inhibitory concentrations, concentrations reported to potentiate antibiotic selection, or co-selective concentrations, can occur at concentrations far below the MIC, in the case of antibiotics^12,145–152^. Therefore, it cannot be ruled out that these non-antibiotic pollutants co-select for AMR at environmentally relevant concentrations. Furthermore, compounds should not be discounted based solely on their individual activity, as interactions with antibiotic pollutants and other compounds may produce effects that are not observed in single compound studies. For example, although gabapentin was reported to exhibit no inhibitory effects against *E. coli*, when tested alone^113^, it potentiated the activity of meropenem and ciprofloxacin when used in combination^114^. Similarly, metformin had antimicrobial effects on a wastewater derived bacterial community, but no co-selective effect on its own. In combination with ciprofloxacin, it potentiated the effect of the antibiotic^32,107^. Prioritised non-antibiotic drugs may also be relevant beyond aquatic environments, particularly in clinical contexts where exposures can occur at higher concentrations and alongside antibiotics, for example, prescribed non-antibiotic drugs may co-occur with antibiotics in the gut during concurrent therapy.

### Principal component analysis of physicochemical properties

To visualise the 100 non-antibiotic pollutants relative to the 119 Gram-negative antibiotics in multivariate physicochemical property space, PCA was performed using eight physicochemical descriptors: hydrogen bond donor count, hydrogen bond acceptor count, cLogD₇. ₄, cLogP, relative PSA, rotatable bond count, globularity score and net charge at pH 7.4. A corresponding PCA and PERMANOVA including molecular weight is provided in Supplementary File 4 for comparison. Principal component (PC) 1 explained 55.2% of the total variance and primarily represented an axis contrasting lipophilicity with hydrogen-bonding capacity, relative PSA and molecular flexibility, as reflected by rotatable bond count (Figs S5.1 & S5.2). PC2 explained a further 13.8% of the variance and was mainly driven by globularity and net charge at pH 7.4 (Figs S5.1 & S5.3).

In the PC1 – PC2 plot, several non-antibiotic pollutants assigned to Priority Groups 1 and 2 generally occupied regions adjacent to, or partially overlapping with, Gram-negative antibiotics (Figure 1). For example, sitagliptin and benzoylecgonine plotted close to a region occupied by fluoroquinolones, including compounds that met either Priority Group 1 or 3 criteria. Similarly, metformin plotted near a region occupied by β-lactams and tetracyclines, some of which met Priority Group 1 and/or 2 criteria. Methylamine, sotalol and atenolol plotted nearby a subset of antibiotics that did not meet any of the Priority Group criteria. By contrast, other Group 1 and 2 non-antibiotic pollutants, including guanylurea, codeine, gabapentin and morphine, appeared as outliers in the PCA space. Priority Group 3 non-antibiotic pollutants appeared separate to antibiotics in the PCA space, despite some having reported antimicrobial activity (e.g. antidepressants). This observation aligns with previous findings that some non-antibiotic drugs, such as antidepressants, are chemically dissimilar to antibiotics, despite having antimicrobial activity^129^.

**Figure 1:**
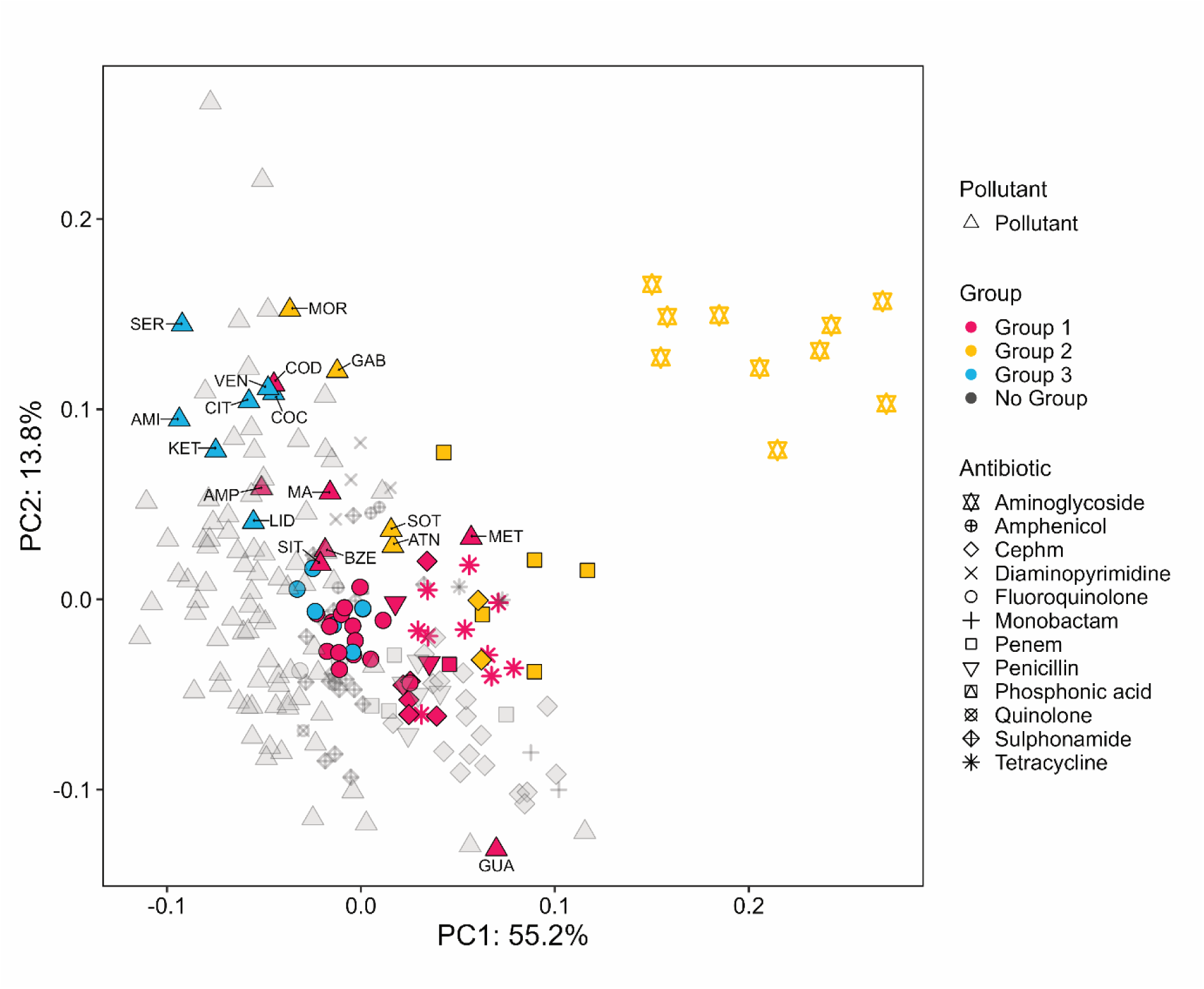
PCA plot (PC1 vs PC2) of eight physicochemical properties: hydrogen bond donor count, hydrogen bond acceptor count, cLogD₇. ₄, cLogP, relative PSA, rotatable bond count, globularity score and net charge at pH 7.4. Prioritised non-antibiotic pollutants are labelled. PC1 vs PC3 is presented in Figure S5.6. **Abbreviations:** AMI, Amitriptyline; AMP, Amphetamine; ATN, Atenolol; BZE, Benzoylecgonine; CIT, Citalopram; COC, Cocaine; COD, Codeine; GAB, Gabapentin; GUA, Guanylurea; KET, Ketamine; LID, Lidocaine; MA, Methylamine; MET, Metformin; MOR, Morphine; SER, Sertraline; SIT, Sitagliptin; SOT, Sotalol; VEN, Venlafaxine.

Aminoglycosides, all of which met Priority Group 2, cluster separately from antibiotics and pollutants within the PCA, this is likely due to their strong polycationic charge. This polycationic charge is related to their uptake and mechanism of action, which involves binding to anionic sites, including the LPS of the outer membrane and anionic regions of porins (e.g., OmpF in *E. coli*), followed by membrane disruption^153–155^.

Pairwise PERMANOVA showed significant differences between antibiotics and non-antibiotic pollutants meeting Priority Group 1 (R2 = 0.16, pseudo-F = 7.50, adjusted p = 0.0003), Group 2 (R2 = 0.33, pseudo-F = 9.20, adjusted p =0.001), and Group 3 (R2 = 0.65, pseudo-F = 20.7, adjusted p = 0.0013) criteria. Although Priority Group 1 and Group 2 showed weaker separation between antibiotics and non-antibiotic pollutants than Group 3, based on their smaller PERMANOVA effect sizes (R2 = 0.16 and 0.33 vs 0.65), aligning with the closer proximity observed in the PCA plot.

Permutation-based tests of multivariate dispersion showed significant difference in dispersion between antibiotics and pollutants in Priority Group 1 (F =7.97, adjusted p = 0.02), but not in Group 2 (F = 1.74, adjusted p = 0.23) and Group 3 (F = 5.12, adjusted p = 0.08). This suggests that the PERMANOVA results for Priority Group 1 show greater variability compared to Priority Groups 2 and 3, likely due to Priority Group 1 spanning more antibiotic classes (fluoroquinolones (n = 16), tetracyclines (n = 10), cephems (n =6), penicillins (n = 2), penems (n =1)), compared to Priority Group 2 (aminoglycosides (n = 10), cephems (n = 2), penems (n = 5)) and Priority Group 3 (fluoroquinolones (n = 6)).

While PCA visualised neighbouring antibiotic classes and groupings, we recommend not excluding compounds on this basis, given that it was used as a visualisation and exploratory tool rather than an exclusion process. Moreover, the identification of pollutants that meet Priority Group 1–3 criteria alone may be sufficient for prioritisation, given that many examples of pollutants meeting these criteria lack clear overlap with the antibiotic dataset but nevertheless have existing evidence of antimicrobial activity and/or co-selective potential for AMR.

### Suggested application of the framework

We propose the following prioritisation approach for identifying compounds with physiochemical properties associated with Gram-negative porin-mediated uptake and intracellular accumulation. Compounds of known environmental importance, such as those identified in environmental monitoring data, should first be filtered to those with a molecular weight of less than or equal to 600 Da, in line with the porin cut-off weight^41^. These chemicals should then undergo physicochemical property screening for porin-mediated uptake and/or intracellular accumulation (**Figure 2**).

**Figure 2:**
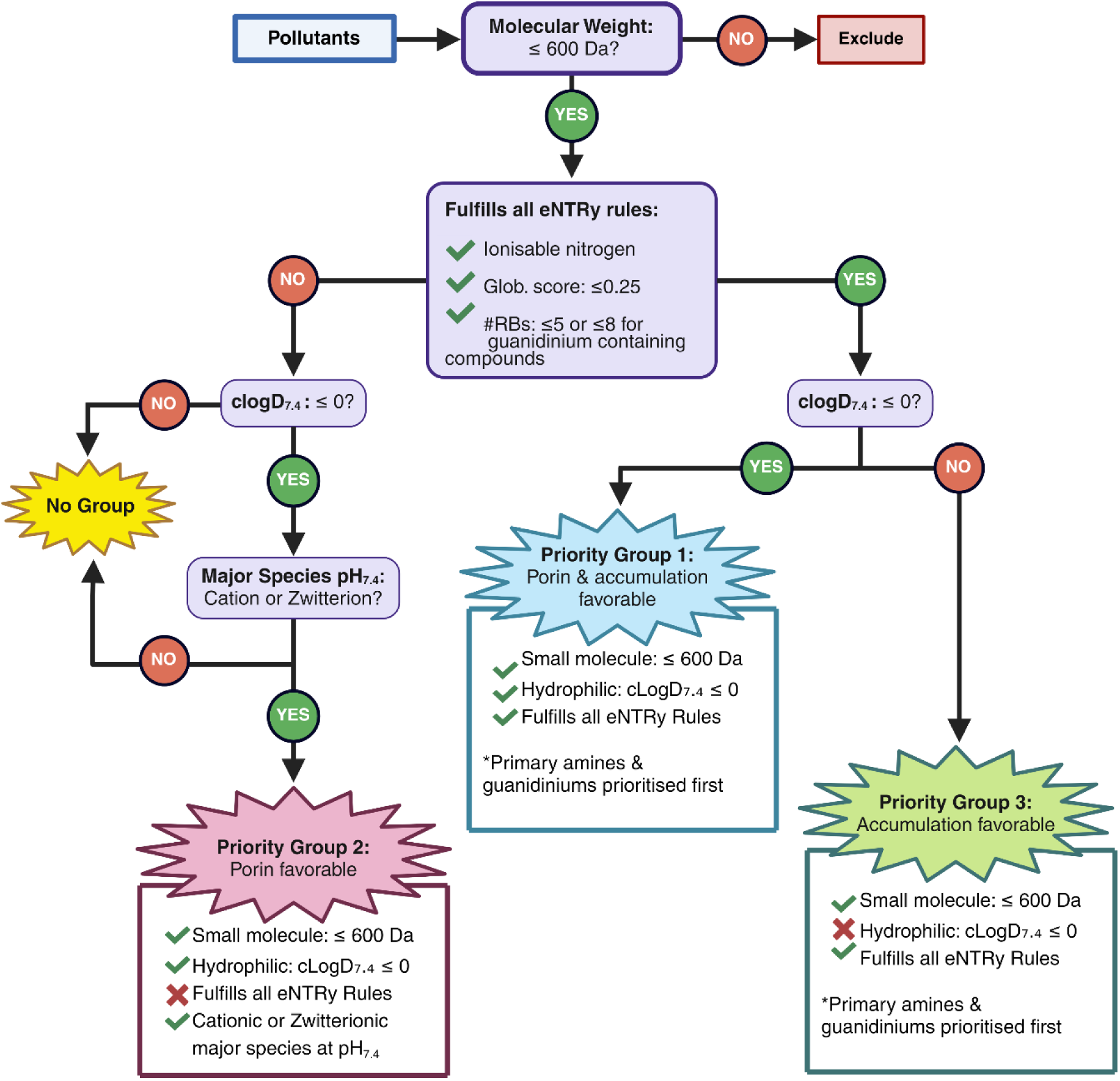
Prioritisation framework flowchart. Pollutants are filtered to ≤600 Da and are assigned into Priority Groups based on physicochemical properties. Created in BioRender. Rossiter, E. (2026) https://BioRender.com/6t43a0i.

We also recommend that the following compounds are prioritised for further investigation into their potential antimicrobial and selective activity at environmental concentrations, both alone and in combination with selective/co-selective co-occurring compounds, such as antibiotics and biocides.

• **Priority Group 1:** *Metformin, guanylurea, sitagliptin*, *amphetamine, methylamine,* codeine, benzoylecgonine.

• **Priority Group 2:** Gabapentin, atenolol, codeine, sotalol, morphine.

• **Priority Group 3:** Ketamine, sertraline, amitriptyline, lidocaine, citalopram, venlafaxine, cocaine.

Primary amine-containing members of Group 1 (italicised above) and in Group 3 (should they be identified in future), should be prioritised first within their Priority Group (Figure 2), as these are reported to have superior capacity for uptake and accumulation independent of cLogD^44^ and to guanidinium-containing compounds, since they are reported to have an accumulation capacity similar to that of primary amine containing compounds^49^.

### Caveats and limitations

Our study has several important factors to consider and guide interpretation. These physiochemical property filters are not intended as proof of antimicrobial or co-selective potential. They define a subset of compounds with properties associated with (1) uptake into Gram-negative cells through porin-mediated uptake and/or (2) accumulation intracellularly based on properties derived in *E. coli*. While eNTRy rules for intracellular accumulation derived from *E. coli* successfully converted an antibiotic with Gram-positive activity only, into a broad-spectrum antibiotic with activity against *A. baumannii, K. pneumoniae*, and *E. cloacae,* it did not have activity against *P. aeruginosa*^44^. Therefore, these properties are expected to generally apply to *E. coli* and other Gram-negatives but may not in every case.

Prioritisation criteria emphasised a subset of properties associated with porin mediated uptake, but uptake can also occur via self-promoted uptake, active transport, or stress (e.g. stress caused by low pH or oxidative stress)^50,156–160^. Many Gram-negative antibiotics, including sulphonamides and trimethoprim, as well as several tetracyclines and β-lactams, exist in neutral or anionic forms at pH 7.4. Our aim was not to imply that only cationic or zwitterionic compounds have the capacity for uptake, but to use a defined subset of physicochemical properties which are favourable for porin-mediated uptake, noting that neutral and negatively charged compounds are generally less favourable than zwitterionic and positively charged compounds^46^. Therefore, this prioritisation framework will not identify all compounds that will enter via porins.

Physiochemical property criteria may not necessarily be equivalent to uptake in an environmental context, where absorption, complexation and abiotic factors, such as pH, can alter the physicochemical properties of such pollutants. The eNTRy rules also include amphiphilic moment, and amine steric hinderance^44^. These parameters cannot be calculated in the eNTRy web-based application and were not determined separately in this study. Finally, physicochemical properties in this study were predicted, therefore they may differ to those which are derived experimentally.

### Future perspectives

Despite limitations, we suggest that integrating bacterial permeability and accumulation properties into pollutant screening offers a practical and novel way to prioritise pollutants for experimental testing. We recognise that further work will be needed to refine, validate, and expand this approach. We suggest that future work should involve experimentally investigating the capacity of such compounds to select for AMR. In future, it would also be important to systematically screen the non-prioritised pollutants for evidence of antimicrobial activity to confirm the validity of this approach. Future work could also extend this approach by incorporating additional descriptors including alternative uptake routes, amphiphilic moment, and steric effects not captured in our prioritisation group criteria.

It would also be valuable to evaluate pollutants across a wider environmental pH range, given the effects of pH on LogD and chemical speciation. In a study across 104 countries, pH of riverine surface waters ranged from 3.30 to 10.46 with an average pH value of 7.65^134^, representing a vast range of pH values that bacteria in these environments can encounter. pH can change the physiochemical properties of compounds relating to uptake and accumulation, and alter bacterial membrane permeability, for example, in *E. coli*, pH can alter expression of porins^161^.

Another extension of this work could include more transformation products of antibiotics and other pollutants. In some cases these compounds may be more toxic than the parent compound^162–165^, and, in the case of antibiotic transformation products, may exert selective pressure for AMR comparable to the parent compound^166^.

While this present study is limited by the pollutants selected, the approach has the potential to be expanded to much larger datasets, representing the thousands of aquatic pollutants encountered by bacteria in the environment. For example, future applications could incorporate real-world water quality monitoring data of organic chemicals in groundwaters and surface waters, alongside chemical inventories, such as the European Chemicals Agency’s chemical database, to identify chemicals currently in use with such properties that are not routinely monitored, thereby supporting their inclusion in future monitoring efforts. In the longer term, if demonstrated to be useful, this approach could also help inform regulatory decision-making for new chemicals in a climate where chemical diversity and the volume of pollutants entering our aquatic environments outpace experimental capabilities.

Finally, the future of this work lies in the systemisation of the screening process through predictive modelling. For example, this could be done through the development of machine learning models to predict properties associated with bacterial uptake and intracellular accumulation, thereby reducing manual screening and enabling high throughput assessment of large pollutant datasets.

## ASSOCIATED CONTENT

**Supporting Information**.

The following files are available free of charge.

**Supplementary File 1:** Word Document, Contains Tables S1.1 and S1.2.

**Supplementary File 2:** Excel Workbook, Contains Tables S2.1 – S2.8

**Supplementary File 3:** Word Document, Contains Tables S3.1 – S3.8

**Supplementary File 4:** Word Document, Contains Supplementary Information relating to PCA including Molecular Weight.

**Supplementary File 5:** Word Document, Contains Supplementary Information relating to PCA excluding Molecular Weight. Including: Figures S5.1 - S5.8 and Table S5.1.

## AUTHOR INFORMATION

### Author Contributions

The manuscript was written through contributions of all authors. All authors have given approval to the final version of the manuscript.

**Emma Rossiter:** Conceptualisation, Data curation, Formal analysis, Investigation, Methodology, Visualisation, Writing – original draft, Writing – review and editing. **April Hayes:** Methodology, Supervision, Writing – review and editing. **Mario Recker:** Methodology, Supervision, Writing – review and editing. **Wiebke Schmidt:** Supervision, Writing – review**. Angus Buckling:** Methodology, Supervision, Writing – review and editing. **William Gaze:** Methodology, Supervision, Writing – review and editing. **Barbara Kasprzyk-Hordern:** Conceptualisation, Methodology, Supervision, Writing – review and editing. **Aimee Murray:** Conceptualisation, Funding acquisition, Methodology, Project administration, Supervision, Writing – review and editing.

### Funding Sources

Emma Rossiter was supported by a Natural Environment Research Council (NERC) GW4+ Doctoral Landscape Training Partnership (GW4+ DLTP) and Environment Agency Collaborative Awards in Science and Engineering studentship (Grant NE/S007504/1). Aimee Murray acknowledges NERC grant NE/W006251/1 which supported April Hayes. The funders had no role in the conception nor the writing of this paper, except for Wiebke Schmidt’s contributions from the Environment Agency.

### Open access statement

For the purpose of open access, the authors have applied a Creative Commons Attribution (CC BY) to any Author Accepted Manuscript version arising.

### Data availability statement

All code and data generated and used in analysis in this study are deposited at Zenodo DOI: https://doi.org/10.5281/zenodo.24689154 and the GitHub repository: https://github.com/e-l-rossiter/Rossiter_et_al_physchem_pollutants.

## ACKNOWLEDGMENTS

Thank you to Daniel Padfield for providing support and advice regarding the statistical methods used in this manuscript, including the publicly available GitHub repository: https://github.com/padpadpadpad/Lear_et_al_2022_stoten, which was modified to produce parts of our script relating to the PERMANOVA.

## Notes

https://github.com/e-l-rossiter/Rossiter_et_al_physchem_pollutants

https://doi.org/10.5281/zenodo.24689154

### Competing Interest Statement

The authors have declared no competing interest.

