## Supplementary_File_1 for "A novel approach to identify aquatic pollutants that could select for antimicrobial resistance: compound prioritisation for environmental risk assessment research"

Contains infromation relating to:

- Non-antibiotic pollutants and their references for being pollutants
- Antibiotics and their references for being Gram-negative antibiotics

**Supplementary Table S1.1:** Non-antibiotic pollutants and their references for being detected in aqautic environments.

| Compound Name | Pollutant class | Description | Chemical kingdom | Chemical superclass | Chemical class | Literature |
| --- | --- | --- | --- | --- | --- | --- |
| Diphenylamine | Industrial chemical | Antioxidant | Organic compounds | Benzenoids | Benzene and substituted derivatives | 1-3 |
| N-phenyl-1-naphthylamine | Industrial chemical | Antioxidant | Organic compounds | Benzenoids | Naphthalenes | 2 |
| 5-amino-2-methylphenol | Industrial chemical | Chemical intermediate - Aromatic; Dye intermediate | Organic compounds | Benzenoids | Phenols | 2,4,5 |
| N, N-dimethylaniline | Industrial chemical | Chemical intermediate - Aromatic; Dye intermediate | Organic compounds | Organic nitrogen compounds | Organonitrogen compounds | 2,6 |
| Nitrobenzene | Industrial chemical | Chemical intermediate - Aromatic; Dye intermediate | Organic compounds | Benzenoids | Benzene and substituted derivatives | 2,7 |
| 1-naphthylamine | Industrial chemical | Chemical intermediate - Aromatic; Dye intermediate; Carcinogen | Organic compounds | Benzenoids | Naphthalenes | 2 |
| 2-naphthylamine | Industrial chemical | Chemical intermediate - Aromatic; Dye intermediate; Carcinogen | Organic compounds | Benzenoids | Naphthalenes | 2 |
| 2(3H)-benzothiazolone | Industrial chemical | Chemical intermediate - Aromatic; Dye intermediate; Rubber intermediate | Organic compounds | Organoheterocyclic compounds | Benzothiazoles | 2,8 |
| Aniline | Industrial chemical | Chemical intermediate - Aromatic; Dye intermediate; Rubber intermediate | Organic compounds | Benzenoids | Benzene and substituted derivatives | 2 |

| | | | | | | |
|---|---|---|---|---|---|---|
| 4-phenoxybutyric acid | Industrial chemical | Chemical intermediate - Aromatic; Herbicide intermediate | Organic compounds | Benzenoids | Phenol ethers | 2 |
| Methylamine | Industrial chemical | Chemical intermediate - Other; Pharmaceutical building block; Pesticide building block; Natural product | Organic compounds | Organic nitrogen compounds | Organonitrogen compounds | 1 |
| p-Benzoquinone | Industrial chemical | Chemical intermediate - Other; Quinone intermediate; Oxidizing agent; Redox-active electrophile | Organic compounds | Organic oxygen compounds | Organooxygen compounds | 2 |
| 1H-benzotriazole | Industrial chemical | Corrosion inhibitor | Organic compounds | Organoheterocyclic compounds | Benzotriazoles | 2,4,9-15 |
| 5-methyl-1H-benzotriazole | Industrial chemical | Corrosion inhibitor | Organic compounds | Organoheterocyclic compounds | Benzotriazoles | 2,10,11,14,16 |
| Ethylenediaminetetraacetic acid | Industrial chemical | Detergent chemical; Chelating agent | Organic compounds | Organic acids and derivatives | Carboxylic acids and derivatives | 17,18 |
| N, N, N’, N'-tetraacetylethylenediamine | Industrial chemical | Detergent chemical; Detergent; Peroxygen bleach activator | Organic compounds | Organic acids and derivatives | Carboxylic acids and derivatives | 2 |
| Tonalide | Industrial chemical | Fragrance chemical; Synthetic Polycyclic Musk | Organic compounds | Benzenoids | Tetralins | 2,19 |
| Linalool | Industrial chemical | Fragrance chemical; Terpene alcohol | Organic compounds | Lipids and lipid-like molecules | Prenol lipids | 2 |
| Terpineol | Industrial chemical | Fragrance chemical; Terpene alcohol | Organic compounds | Lipids and lipid-like molecules | Prenol lipids | 2 |
| 1-decanol | Industrial chemical | Petrochemical solvent | Organic compounds | Lipids and lipid-like molecules | Fatty Acyls | 2 |
| Cyclohexanone | Industrial chemical | Petrochemical solvent | Organic compounds | Organic oxygen compounds | Organooxygen compounds | 2 |

| | | | | | | |
|---|---|---|---|---|---|---|
| Ethylbenzene | Industrial chemical | Petrochemical solvent | Organic compounds | Benzenoids | Benzene and substituted derivatives | 2 |
| Acenaphthene | Industrial chemical | Polycyclic aromatic hydrocarbon | Organic compounds | Benzenoids | Naphthalenes | 2 |
| Fluoranthene | Industrial chemical | Polycyclic aromatic hydrocarbon | Organic compounds | Benzenoids | Naphthalenes | 2 |
| Melamine | Industrial chemical | Resin monomer | Organic compounds | Organoheterocyclic compounds | Triazines | 2,15,20-22 |
| Benzophenone | Industrial chemical | UV / photochemical additive | Organic compounds | Benzenoids | Benzene and substituted derivatives | 2,8 |
| N-nitrosodiphenylamine | Industrial chemical | Vulcanization inhibitor; rubber manufacturing; historical | Organic compounds | Benzenoids | Benzene and substituted derivatives | 2,3 |
| Ranitidine | Non-antibiotic drug | Acid-reducing agent | Organic compounds | Organic nitrogen compounds | Organonitrogen compounds | 2,8,15,23,24 |
| Ketamine | Non-antibiotic drug | Anaesthetic; Antidepressant | Organic compounds | Benzenoids | Benzene and substituted derivatives | 2,15,25-29 |
| Lidocaine | Non-antibiotic drug | Anaesthetic; Local anaesthetic | Organic compounds | Benzenoids | Benzene and substituted derivatives | 2,15,20,23,27,30 |
| Acetaminophen | Non-antibiotic drug | Analgesic; Antipyretic | Organic compounds | Benzenoids | Phenols | 15,23,24,27,28,30-35 |
| Acetylsalicylic acid | Non-antibiotic drug | Analgesic; Antipyretic; NSAID | Organic compounds | Benzenoids | Benzene and substituted derivatives | 32 |

| | | | | | | |
|---|---|---|---|---|---|---|
| Diclofenac | Non-antibiotic drug | Analgesic; Antipyretic; NSAID | Organic compounds | Benzenoids | Benzene and substituted derivatives | 2,12,13,15,23,27-29,31-33 |
| Ibuprofen | Non-antibiotic drug | Analgesic; Antipyretic; NSAID | Organic compounds | Phenylpropanoids and polyketides | Phenylpropanoic acids | 2,15,23,24,28,31-34,36 |
| Naproxen | Non-antibiotic drug | Analgesic; Antipyretic; NSAID | Organic compounds | Benzenoids | Naphthalenes | 2,13,15,23,24,27,28,30-33 |
| Codeine | Non-antibiotic drug | Analgesic; Opioid | Organic compounds | Alkaloids and derivatives | Morphinans | 2,8,23-26,29 |
| Hydrocodone | Non-antibiotic drug | Analgesic; Opioid | Organic compounds | Alkaloids and derivatives | Morphinans | 2,23,29 |
| Morphine | Non-antibiotic drug | Analgesic; Opioid | Organic compounds | Alkaloids and derivatives | Morphinans | 2,15,23,25,28 |
| Tramadol | Non-antibiotic drug | Analgesic; Opioid | Organic compounds | Benzenoids | Phenol ethers | 2,12,13,23,25-28 |
| Venlafaxine | Non-antibiotic drug | Antidepressant; SNRI antidepressant | Organic compounds | Benzenoids | Phenol ethers | 2,12,13,15,23,25,26,30,31,33,37 |
| Citalopram | Non-antibiotic drug | Antidepressant; SSRI antidepressant | Organic compounds | Benzenoids | Benzene and substituted derivatives | 2,15,25-31,37 |
| Fluoxetine | Non-antibiotic drug | Antidepressant; SSRI antidepressant | Organic compounds | Benzenoids | Benzene and substituted derivatives | 2,15,23,25,28,31,37 |
| Sertraline | Non-antibiotic drug | Antidepressant; SSRI antidepressant | Organic compounds | Benzenoids | Tetralins | 2,15,23,24,28,31,37 |

| | | | | | | |
|---|---|---|---|---|---|---|
| Amitriptyline | Non-antibiotic drug | Antidepressant; TCA antidepressant | Organic compounds | Benzenoids | Dibenzocycloheptenes | 2,15,23,25,28 |
| Carbamazepine | Non-antibiotic drug | Antiepileptic; Anticonvulsant | Organic compounds | Organoheterocyclic compounds | Benzazepines | 2,8,9,13,15,23,24,27,28,30-35,37 |
| Gabapentin | Non-antibiotic drug | Antiepileptic; Anticonvulsant | Organic compounds | Organic acids and derivatives | Carboxylic acids and derivatives | 2,8,15,20,21,23,30 |
| Lamotrigine | Non-antibiotic drug | Antiepileptic; Anticonvulsant | Organic compounds | Benzenoids | Benzene and substituted derivatives | 2,15,23,27 |
| Cetirizine | Non-antibiotic drug | Antihistamine | Organic compounds | Benzenoids | Benzene and substituted derivatives | 2,30 |
| Sitagliptin | Non-antibiotic drug | Antihyperglycemic; Antidiabetic | Organic compounds | Organic acids and derivatives | Carboxylic acids and derivatives | 13,15,28,30,38 |
| Metformin | Non-antibiotic drug | Antihyperglycemic; Antidiabetic; Biguanide | Organic compounds | Organic nitrogen compounds | Organonitrogen compounds | 8,13,15,21,23,28,30,33,39 |
| Gliclazide | Non-antibiotic drug | Antihyperglycemic; Antidiabetic; Sulfonylurea | Organic compounds | Benzenoids | Benzene and substituted derivatives | 2,23 |
| Atenolol | Non-antibiotic drug | Antihypertensive; Beta blocker | Organic compounds | Benzenoids | Benzene and substituted derivatives | 2,8,12,15,23,26,30,40 |
| Sotalol | Non-antibiotic drug | Antihypertensive; Beta blocker | Organic compounds | Benzenoids | Benzene and substituted derivatives | 40<br>2,8,13,29,40 |
| Estradiol | Non-antibiotic drug | Estrogen | Organic compounds | Lipids and lipid-like molecules | Steroids and steroid derivatives | 32 |

| | | | | | | |
|---|---|---|---|---|---|---|
| Estriol | Non-antibiotic drug | Estrogen | Organic compounds | Lipids and lipid-like molecules | Steroids and steroid derivatives | 32 |
| Amphetamine | Non-antibiotic drug | Stimulant; CNS Stimulant | Organic compounds | Benzenoids | Benzene and substituted derivatives | 15,25,26,28,41 |
| Cocaine | Non-antibiotic drug | Stimulant; CNS Stimulant; Anaesthetic; Local anaesthetic | Organic compounds | Benzenoids | Benzene and substituted derivatives | 2,26-29 |
| Modafinil | Non-antibiotic drug | Stimulant; CNS Stimulant; Wakefulness-Promoting Agent | Organic compounds | Benzenoids | Benzene and substituted derivatives | 2,23 |
| Clofibric acid | Non-antibiotic drug metabolite | Metabolite; Active Metabolite; Non-antibiotic drug metabolite; Clofibrate metabolite; Lipid-lowering agent | Organic compounds | Benzenoids | Benzene and substituted derivatives | 13,15,32,40 |
| Acetaminophen sulfate | Non-antibiotic drug metabolite | Metabolite; Non-antibiotic drug metabolite; Analgesic; Antipyretic | Organic compounds | Organic acids and derivatives | Organic sulfuric acids and derivatives | 34 |
| 10,11-dihydroxycarbamazepine | Non-antibiotic drug metabolite | Metabolite; Non-antibiotic drug metabolite; Carbamazepine metabolite | Organic compounds | Organoheterocyclic compounds | Benzazepines | 2,13,15,28,34 |
| Carbamazepine-10,11-epoxide | Non-antibiotic drug metabolite | Metabolite; Non-antibiotic drug metabolite; Carbamazepine metabolite | Organic compounds | Organoheterocyclic compounds | Benzazepines | 2,8,13,20,23,28,31,34 |
| Benzoylecgonine | Non-antibiotic drug metabolite | Metabolite; Non-antibiotic drug metabolite; Cocaine metabolite | Organic compounds | Benzenoids | Benzene and substituted derivatives | 2,15,25-29 |
| 2-hydroxyibuprofen | Non-antibiotic drug metabolite | Metabolite; Non-antibiotic drug metabolite; Ibuprofen metabolite | Organic compounds | Phenylpropanoids and polyketides | Phenylpropanoic acids | 12,13,31,36 |

| | | | | | | |
|---|---|---|---|---|---|---|
| Guanylurea | Non-antibiotic drug metabolite | Metabolite; Non-antibiotic drug metabolite; Metformin metabolite | Organic compounds | Organic acids and derivatives | Organic carbonic acids and derivatives | 21,33,39 |
| (2,4-Dichlorophenoxy) acetic acid | Pesticide | Herbicide; Synthetic auxin | Organic compounds | Benzenoids | Benzene and substituted derivatives | 2,15,42,43 |
| 2-methyl-4-chlorophenoxyacetic acid | Pesticide | Herbicide; Synthetic auxin | Organic compounds | Benzenoids | Benzene and substituted derivatives | 2,15,42,43 |
| Aclonifen | Pesticide | Herbicide; Solanesyl diphosphate synthase inhibitor | Organic compounds | Benzenoids | Benzene and substituted derivatives | 2 |
| Atrazine | Pesticide | Herbicide; Photosystem II inhibitor | Organic compounds | Organoheterocyclic compounds | Triazines | 2,12,15,35,42,44,45 |
| Bentazone | Pesticide | Herbicide; Photosystem II inhibitor | Organic compounds | Benzenoids | | 2,12,15,42 |
| Dicamba | Pesticide | Herbicide; Synthetic auxin | Organic compounds | Benzenoids | Benzene and substituted derivatives | 2 |
| Dichlobenil | Pesticide | Herbicide; Cellulose synthesis inhibitor | Organic compounds | Benzenoids | Benzene and substituted derivatives | 46 |
| Diuron | Pesticide | Herbicide; Photosystem II inhibitor | Organic compounds | Benzenoids | Benzene and substituted derivatives | 2,12,42,45 |
| Flufenacet | Pesticide | Herbicide; Very-Long-Chain Fatty Acid synthesis inhibitor | Organic compounds | Benzenoids | Benzene and substituted derivatives | 2,45,47 |

| | | | | | | |
|---|---|---|---|---|---|---|
| Metazachlor | Pesticide | Herbicide; Very-Long-Chain Fatty Acid synthesis inhibitor | Organic compounds | Benzenoids | Benzene and substituted derivatives | 2,47 |
| Methylchlorophenoxypropionic acid | Pesticide | Herbicide; Synthetic auxin | Organic compounds | Benzenoids | Benzene and substituted derivatives | 2,15,35,42 |
| Propyzamide | Pesticide | Herbicide; Microtubule inhibitor | Organic compounds | Benzenoids | Benzene and substituted derivatives | 2,48 |
| Simazine | Pesticide | Herbicide; Photosystem II inhibitor | Organic compounds | Organoheterocyclic compounds | Triazines | 2,15,42,44 |
| Terbutryn | Pesticide | Herbicide; Photosystem II inhibitor | Organic compounds | Organoheterocyclic compounds | Triazines | 2,49 |
| Acetamiprid | Pesticide | Insecticide; Nicotinic acetylcholine receptor competitive modulator | Organic compounds | Organoheterocyclic compounds | Pyridines and derivatives | 2,50 |
| Chlorantraniliprole | Pesticide | Insecticide; Ryanodine receptor modulator | Organic compounds | Organoheterocyclic compounds | Pyridines and derivatives | 2 |
| Clothianidin | Pesticide | Insecticide; Nicotinic acetylcholine receptor competitive modulator | Organic compounds | Organoheterocyclic compounds | Azoles | 2,29,45,50 |
| Cyantraniliprole | Pesticide | Insecticide; Ryanodine receptor modulator | Organic compounds | Benzenoids | Benzene and substituted derivatives | 2 |
| Fipronil | Pesticide | Insecticide; GABA-gated chloride channel blocker | Organic compounds | Organoheterocyclic compounds | Azoles | 2,12,45,51 |
| Flupyradifurone | Pesticide | Insecticide; Nicotinic acetylcholine receptor competitive modulator | Organic compounds | Organoheterocyclic compounds | Pyridines and derivatives | 2 |

| | | | | | | |
|---|---|---|---|---|---|---|
| Imidacloprid | Pesticide | Insecticide; Nicotinic acetylcholine receptor competitive modulator | Organic compounds | Organic nitrogen compounds | Organonitrogen compounds | 2,15,45,51 |
| Isoprocarb | Pesticide | Insecticide; Acetylcholinesterase inhibitor | Organic compounds | Benzenoids | Benzene and substituted derivatives | 2,44 |
| Metaflumizone | Pesticide | Insecticide; Sodium channel blocker | Organic compounds | Phenylpropanoids and polyketides | Stilbenes | 2 |
| Schradan | Pesticide | Insecticide; Acetylcholinesterase inhibitor | Organic compounds | Organic acids and derivatives | Organic phosphoric acids and derivatives | 2 |
| Spirotetramat | Pesticide | Insecticide; Acetyl CoA Carboxylase inhibitor | Organic compounds | Benzenoids | Benzene and substituted derivatives | 2 |
| N,N-diethyl-m-toluamide | Pesticide | Insecticide; Insect chemosensory system disruptor (repellent) | Organic compounds | Benzenoids | Benzene and substituted derivatives | 2,8,12,15,35,52,53 |
| ((4-Fluorophenyl) (propan-2-yl) carbamoyl) methanesulfonic acid | Pesticide metabolite | Herbicide metabolite | Organic compounds | Benzenoids | Benzene and substituted derivatives | 2 |
| 2,6-Dichlorobenzamide | Pesticide metabolite | Herbicide Metabolite | Organic compounds | Benzenoids | Benzene and substituted derivatives | 2,15,47 |
| Chloridazon-desphenyl | Pesticide metabolite | Herbicide Metabolite | Organic compounds | Organoheterocyclic compounds | Diazines | 2,12 |
| Metazachlor ESA | Pesticide metabolite | Herbicide Metabolite; Metazachlor Metabolite | Organic compounds | Benzenoids | Benzene and substituted derivatives | 2,47 |

| | | | | | | |
|---|---|---|---|---|---|---|
| Fipronil sulfone | Pesticide metabolite | Insecticide metabolite; Fipronil metabolite | Organic compounds | Organoheterocyclic compounds | Azoles | 2,54 |
| Caffeine | Lifestyle product | Stimulant; CNS Stimulant | Organic compounds | Organoheterocyclic compounds | Imidazopyrimidines | 2,8,12,15,23,25,28,33-35 |
| Cotinine | Lifestyle product metabolite | Metabolite; Nicotine metabolite | Organic compounds | Organoheterocyclic compounds | Pyridines and derivatives | 2,15,21,25,26,28-30,35 |
| Salicylic acid | Personal care product | Dermatologic keratolytic; Plant hormone | Organic compounds | Benzenoids | Benzene and substituted derivatives | 31 |
| Sulisobenzone | Personal care product | UV filter; Use in sunscreens | Organic compounds | Benzenoids | Benzene and substituted derivatives | 20,28,29 |

2

**Supplementary Table S1.2:** Antibiotic and their references citing them as being gram-negative active compounds.

| Antibiotic Class | Compound Name | Mechanism of action | REF |
| --- | --- | --- | --- |
| Aminoglycoside | Amikacin | 30S Ribosome | [55] |
| Aminoglycoside | Arbekacin | 30S Ribosome | [55] |
| Aminoglycoside | Dibekacin | 30S Ribosome | [55] |
| Aminoglycoside | Gentamicin | 30S Ribosome | [55] |
| Aminoglycoside | Isepamicin | 30S Ribosome | [55] |
| Aminoglycoside | Kanamycin A | 30S Ribosome | [55] |
| Aminoglycoside | Netilmicin | 30S Ribosome | [55] |
| Aminoglycoside | Sisomicin | 30S Ribosome | [55] |
| Aminoglycoside | Streptomycin | 30S Ribosome | [55] |
| Aminoglycoside | Tobramycin | 30S Ribosome | [55] |
| Amphenicol | Chloramphenicol | 50S Ribosome | [55] |
| Amphenicol | Florfenicol | 50S Ribosome | [56] |
| Amphenicol | Thiamphenicol | 50S Ribosome | [57] |
| Diaminopyrimidine | Aditoprim | Dihydrofolate reductase inhibitor | [58] |
| Diaminopyrimidine | Iclaprim | Dihydrofolate reductase inhibitor | [55] |
| Diaminopyrimidine | Tetroxoprim | Dihydrofolate reductase inhibitor | [59] |
| Diaminopyrimidine | Trimethoprim | Dihydrofolate reductase inhibitor | [55] |
| Phosphonic acid | Fosfomycin | Cell wall biosynthesis | [55] |
| Quinolone | Nalidixic acid | DNA synthesis | [55] |
| Quinolone; Fluoroquinolone | Ciprofloxacin | DNA synthesis | [55] |
| Quinolone; Fluoroquinolone | Clinafloxacin | DNA synthesis | [55] |
| Quinolone; Fluoroquinolone | Danofloxacin | DNA synthesis | [55] |
| Quinolone; Fluoroquinolone | Delafloxacin | DNA synthesis | [55] |
| Quinolone; Fluoroquinolone | Difloxacin | DNA synthesis | [55] |
| Quinolone; Fluoroquinolone | Dx-619 | DNA synthesis | [55] |
| Quinolone; Fluoroquinolone | Enoxacin | DNA synthesis | [55] |

| | | | |
|---|---|---|---|
| Quinolone; Fluoroquinolone | Fleroxacin | DNA synthesis | [55] |
| Quinolone; Fluoroquinolone | Garenoxacin | DNA synthesis | [55] |
| Quinolone; Fluoroquinolone | Gatifloxacin | DNA synthesis | [55] |
| Quinolone; Fluoroquinolone | Gemifloxacin | DNA synthesis | [55] |
| Quinolone; Fluoroquinolone | Grepafloxacin | DNA synthesis | [55] |
| Quinolone; Fluoroquinolone | Levofloxacin | DNA synthesis | [55] |
| Quinolone; Fluoroquinolone | Lomefloxacin | DNA synthesis | [55] |
| Quinolone; Fluoroquinolone | Moxifloxacin | DNA synthesis | [55] |
| Quinolone; Fluoroquinolone | Nadifloxacin | DNA synthesis | [55] |
| Quinolone; Fluoroquinolone | Norfloxacin | DNA synthesis | [55] |
| Quinolone; Fluoroquinolone | Ofloxacin | DNA synthesis | [60] |
| Quinolone; Fluoroquinolone | Pefloxacin | DNA synthesis | [55] |
| Quinolone; Fluoroquinolone | Rufloxacin | DNA synthesis | [55] |
| Quinolone; Fluoroquinolone | Sitafloxacin | DNA synthesis | [55] |
| Quinolone; Fluoroquinolone | Sparfloxacin | DNA synthesis | [55] |
| Quinolone; Fluoroquinolone | Temafloxacin | DNA synthesis | [55] |
| Quinolone; Fluoroquinolone | Trovafloxacin | DNA synthesis | [55] |
| Sulphonamide | Sulfabenzamide | Folate metabolism | [55] |
| Sulphonamide | Sulfacetamide | Folate metabolism | [55] |
| Sulphonamide | Sulfachlorpyridazine | Folate metabolism | [55] |
| Sulphonamide | Sulfadiazine | Folate metabolism | [55] |
| Sulphonamide | Sulfadimethoxine | Folate metabolism | [55] |
| Sulphonamide | Sulfaguanidine | Folate metabolism | [55] |
| Sulphonamide | Sulfamerazine | Folate metabolism | [55] |
| Sulphonamide | Sulfameter | Folate metabolism | [55] |
| Sulphonamide | Sulfamethazine | Folate metabolism | [55] |
| Sulphonamide | Sulfamethizole | Folate metabolism | [55] |
| Sulphonamide | Sulfamethoxazole | Folate metabolism | [55] |
| Sulphonamide | Sulfamethoxypyridazine | Folate metabolism | [55] |
| Sulphonamide | Sulfamonomethoxine | Folate metabolism | [55] |
| Sulphonamide | Sulfanitran | Folate metabolism | [55] |

| | | | |
|---|---|---|---|
| Sulphonamide | Sulfaphenazole | Folate metabolism | [55] |
| Sulphonamide | Sulfapyridine | Folate metabolism | [55] |
| Sulphonamide | Sulfaquinoxaline | Folate metabolism | [55] |
| Sulphonamide | Sulfathiazole | Folate metabolism | [55] |
| Sulphonamide | Sulfisoxazole | Folate metabolism | [55] |
| Tetracycline | Chlortetracycline | 30S Ribosome | [55] |
| Tetracycline | Demeclocycline | 30S Ribosome | [55] |
| Tetracycline | Doxycycline | 30S Ribosome | [55] |
| Tetracycline | Eravacycline | 30S Ribosome | [61] |
| Tetracycline | Meclocycline | 30S Ribosome | [55] |
| Tetracycline | Methacycline | 30S Ribosome | [55] |
| Tetracycline | Minocycline | 30S Ribosome | [55] |
| Tetracycline | Omadacycline | 30S Ribosome | [55] |
| Tetracycline | Oxytetracycline | 30S Ribosome | [55] |
| Tetracycline | Rolitetracycline | 30S Ribosome | [62] |
| Tetracycline | Tetracycline | 30S Ribosome | [55] |
| Tetracycline | Tigecycline | 30S Ribosome | [55] |
| β-lactam; Penem; Carbapenem | Biapenem | Cell wall biosynthesis | [63] |
| β-lactam; Penem; Carbapenem | Doripenem | Cell wall biosynthesis | [55] |
| β-lactam; Penem; Carbapenem | Ertapenem | Cell wall biosynthesis | [55] |
| β-lactam; Penem | Faropenem | Cell wall biosynthesis | [55] |
| β-lactam; Penem; Carbapenem | Imipenem | Cell wall biosynthesis | [55] |
| β-lactam; Penem; Carbapenem | Lenapenem | Cell wall biosynthesis | [64] |
| β-lactam; Penem; Carbapenem | Meropenem | Cell wall biosynthesis | [55] |
| β-lactam; Penem; Carbapenem | Sulopenem | Cell wall biosynthesis | [65] |
| β-lactam; Penem; Carbapenem | Tebipenem | Cell wall biosynthesis | [66] |
| β-lactam; Penem; Carbapenem | Tomopenem | Cell wall biosynthesis | [55] |
| β-lactam; Cephm; Carbacephem | Loracarbef | Cell wall biosynthesis | [55] |
| β-lactam; Cephm; Cephalosporin | Cefaclor | Cell wall biosynthesis | [55] |
| β-lactam; Cephm; Cephalosporin | Cefadroxil | Cell wall biosynthesis | [55] |
| β-lactam; Cephm; Cephalosporin | Cefamandole | Cell wall biosynthesis | [55] |

| | | | |
| --- | --- | --- | --- |
| β-lactam; Cephm; Cephalosporin | Cefazolin | Cell wall biosynthesis | [55] |
| β-lactam; Cephm; Cephalosporin | Cefdinir | Cell wall biosynthesis | [55] |
| β-lactam; Cephm; Cephalosporin | Cefditoren | Cell wall biosynthesis | [55] |
| β-lactam; Cephm; Cephalosporin | Cefepime | Cell wall biosynthesis | [55] |
| β-lactam; Cephm; Cephalosporin | Cefetamet | Cell wall biosynthesis | [55] |
| β-lactam; Cephm; Cephalosporin | Cefixime | Cell wall biosynthesis | [55] |
| β-lactam; Cephm; Cephalosporin | Cefmetazole | Cell wall biosynthesis | [55] |
| β-lactam; Cephm; Cephalosporin | Cefotaxime | Cell wall biosynthesis | [55] |
| β-lactam; Cephm; Cephalosporin | Cefotetan | Cell wall biosynthesis | [55] |
| β-lactam; Cephm; Cephalosporin | Cefoxitin | Cell wall biosynthesis | [55] |
| β-lactam; Cephm; Cephalosporin | Cefpirome | Cell wall biosynthesis | [55] |
| β-lactam; Cephm; Cephalosporin | Cefpodoxime | Cell wall biosynthesis | [55] |
| β-lactam; Cephm; Cephalosporin | Cefprozil | Cell wall biosynthesis | [55] |
| β-lactam; Cephm; Cephalosporin | Ceftazidime | Cell wall biosynthesis | [55] |
| β-lactam; Cephm; Cephalosporin | Ceftibuten | Cell wall biosynthesis | [55] |
| β-lactam; Cephm; Cephalosporin | Ceftizoxime | Cell wall biosynthesis | [55] |
| β-lactam; Cephm; Cephalosporin | Ceftobiprole | Cell wall biosynthesis | [55] |
| β-lactam; Cephm; Cephalosporin | Ceftriaxone | Cell wall biosynthesis | [55] |
| β-lactam; Cephm; Cephalosporin | Cefuroxime | Cell wall biosynthesis | [55] |
| β-lactam; Cephm; Cephalosporin | Cephalexin | Cell wall biosynthesis | [55] |
| β-lactam; Cephm; Cephalosporin | Cephalothin | Cell wall biosynthesis | [55] |
| β-lactam; Cephm; Cephalosporin | Cephradine | Cell wall biosynthesis | [55] |
| β-lactam; Monobactam | Aztreonam | Cell wall biosynthesis | [55] |
| β-lactam; Monobactam | Tigemonam | Cell wall biosynthesis | [67] |
| β-lactam; Penicillin | Amoxicillin | Cell wall biosynthesis | [55] |
| β-lactam; Penicillin | Ampicillin | Cell wall biosynthesis | [55] |
| β-lactam; Penicillin | Azlocillin | Cell wall biosynthesis | [55] |
| β-lactam; Penicillin | Carbenicillin | Cell wall biosynthesis | [55] |
| β-lactam; Penicillin | Mezlocillin | Cell wall biosynthesis | [55] |
| β-lactam; Penicillin | Piperacillin | Cell wall biosynthesis | [55] |
| β-lactam; Penicillin | Ticarcillin | Cell wall biosynthesis | [55] |
