## Supplementary_File_3 for "A novel approach to identify aquatic pollutants that could select for antimicrobial resistance: compound prioritisation for environmental risk assessment research"

Contains infromation relating to:

- Physicochemical properties of antibiotics meeeting priority group criteria
- Chemical structures for prioritised pollutants

**Table S3.1:** Physicochemical properties of antibiotics meeting Priority Group 1 Criteria.

| Name | Class | MOA | MW (Da) | Rel PSA (%) | HBD | HBA | RB | Glob | clogP | $clogD_{7.4}$ | $spp_{7.4}$ | % $spp_{7.4}$ | Net $Charge_{7.4}$ | Ion Nitrogen |
|---|---|---|---|---|---|---|---|---|---|---|---|---|---|---|
| Loracarbef | Cephm - Carbacephem | Cell wall biosynthesis | 349 | 26 | 3 | 5 | 4 | 0.07 | -2.4 | -2.79 | Anion | 60% | -0.6 | Primary Amine |
| Cefaclor | Cephm - Cephalosporin | Cell wall biosynthesis | 367 | 27 | 3 | 5 | 4 | 0.06 | -2.31 | -2.7 | Anion | 60% | -0.6 | Primary Amine |
| Cefadroxil | Cephm - Cephalosporin | Cell wall biosynthesis | 363 | 30 | 4 | 6 | 4 | 0.06 | -2.45 | -2.84 | Anion | 59% | -0.61 | Primary Amine |
| Cefalexin | Cephm - Cephalosporin | Cell wall biosynthesis | 347 | 26 | 3 | 5 | 4 | 0.08 | -2.14 | -2.53 | Anion | 60% | -0.6 | Primary Amine |
| Cefprozil | Cephm - Cephalosporin | Cell wall biosynthesis | 389 | 28 | 4 | 6 | 5 | 0.2 | -1.92 | -2.31 | Anion | 59% | -0.61 | Primary Amine |
| Cefradine | Cephm - Cephalosporin | Cell wall biosynthesis | 349 | 26 | 3 | 5 | 4 | 0.07 | -2.45 | -2.69 | Zwitterion | 61% | -0.39 | Primary Amine |
| Ciprofloxacin | Fluoroquinolone | DNA synth | 331 | 17 | 2 | 6 | 3 | 0.04 | -0.77 | -0.79 | Zwitterion | 92% | +0.02 | Secondary Amine |
| Clinafloxacin | Fluoroquinolone | DNA synth | 365 | 19 | 2 | 6 | 3 | 0.07 | -0.41 | -0.44 | Zwitterion | 93% | +0.12 | Primary Amine |
| Danofloxacin | Fluoroquinolone | DNA synth | 357 | 13 | 1 | 6 | 3 | 0.1 | 0.14 | -0.02 | Zwitterion | 61% | -0.32 | Tertiary Amine |
| Dx-619 | Fluoroquinolone | DNA synth | 401 | 17 | 2 | 7 | 5 | 0.07 | -1.04 | -1.05 | Zwitterion | 94% | +0.08 | Primary Amine |
| Enoxacin | Fluoroquinolone | DNA synth | 320 | 20 | 2 | 7 | 3 | 0.05 | -0.94 | -0.97 | Zwitterion | 92% | -0.02 | Secondary Amine |
| Fleroxacin | Fluoroquinolone | DNA synth | 369 | 13 | 1 | 6 | 4 | 0.06 | -0.16 | -0.2 | Zwitterion | 81% | 0 | Tertiary Amine |
| Gatifloxacin | Fluoroquinolone | DNA synth | 375 | 16 | 2 | 7 | 4 | 0.08 | -0.54 | -0.56 | Zwitterion | 98% | +0.01 | Secondary Amine |
| Gemifloxacin | Fluoroquinolone | DNA synth | 389 | 24 | 2 | 9 | 5 | 0.03 | -0.91 | -0.91 | Zwitterion | 97% | +0.03 | Primary Amine |
| Levofloxacin | Fluoroquinolone | DNA synth | 361 | 15 | 1 | 7 | 2 | 0.04 | -0.8 | -0.85 | Zwitterion | 87% | -0.07 | Tertiary Amine |
| Lomefloxacin | Fluoroquinolone | DNA synth | 351 | 15 | 2 | 6 | 3 | 0.07 | -0.22 | -0.22 | Zwitterion | 89% | +0.07 | Secondary Amine |
| Moxifloxacin | Fluoroquinolone | DNA synth | 401 | 15 | 2 | 7 | 4 | 0.09 | -0.49 | -0.5 | Zwitterion | 96% | +0.05 | Secondary Amine |
| Norfloxacin | Fluoroquinolone | DNA synth | 319 | 17 | 2 | 6 | 3 | 0.05 | -0.87 | -0.89 | Zwitterion | 92% | +0.02 | Secondary Amine |

| | | | | | | | | | | | | | | |
|---|---|---|---|---|---|---|---|---|---|---|---|---|---|---|
| Ofloxacin | Fluoroquinolone | DNA synth | 361 | 15 | 1 | 7 | 2 | 0.05 | -0.8 | -0.85 | Zwitterion | 87% | -0.07 | Tertiary Amine |
| Pefloxacin | Fluoroquinolone | DNA synth | 333 | 14 | 1 | 6 | 3 | 0.07 | -0.46 | -0.5 | Zwitterion | 87% | -0.03 | Tertiary Amine |
| Rufloxacin | Fluoroquinolone | DNA synth | 363 | 14 | 1 | 6 | 2 | 0.05 | -0.71 | -0.76 | Zwitterion | 87% | -0.06 | Tertiary Amine |
| Sitafloxacin | Fluoroquinolone | DNA synth | 409 | 18 | 2 | 6 | 3 | 0.08 | -0.14 | -0.17 | Zwitterion | 92% | +0.13 | Primary Amine |
| Biapenem | Penem - Carbapenem | Cell wall biosynthesis | 351 | 22 | 2 | 5 | 4 | 0.07 | -6.05 | -5.44 | Zwitterion | 100% | 0 | Pyrazolo-triazolium |
| Amoxicillin | Penicillin | Cell wall biosynthesis | 365 | 28 | 4 | 6 | 4 | 0.11 | -2.31 | -2.71 | Anion | 51% | -0.61 | Primary Amine |
| Ampicillin | Penicillin | Cell wall biosynthesis | 349 | 24 | 3 | 5 | 4 | 0.16 | -2.01 | -2.4 | Anion | 60% | -0.6 | Primary Amine |
| Chlortetracycline | Tetracycline | 30S Ribosome | 478 | 30 | 5 | 9 | 2 | 0.15 | -0.39 | -0.79 | Anion | 83% | -0.8 | Tertiary Amine |
| Demeclocycline | Tetracycline | 30S Ribosome | 464 | 34 | 6 | 9 | 2 | 0.13 | -3.33 | -4.23 | Anion | 83% | -0.82 | Tertiary Amine |
| Doxycycline | Tetracycline | 30S Ribosome | 444 | 31 | 5 | 9 | 2 | 0.11 | -0.69 | -1 | Anion | 90% | -1.31 | Tertiary Amine |
| Eravacycline | Tetracycline | 30S Ribosome | 558 | 27 | 6 | 10 | 5 | 0.09 | -3.73 | -4.02 | Anion | 43% | -0.74 | Tertiary Amine |
| Meclocycline | Tetracycline | 30S Ribosome | 476 | 33 | 6 | 9 | 2 | 0.15 | -3.13 | -4.11 | Anion | 90% | -0.82 | Tertiary Amine |
| Methacycline | Tetracycline | 30S Ribosome | 442 | 34 | 6 | 9 | 2 | 0.2 | -3.71 | -4.54 | Anion | 90% | -0.68 | Tertiary Amine |
| Minocycline | Tetracycline | 30S Ribosome | 457 | 27 | 5 | 9 | 3 | 0.14 | -2.81 | -3.33 | Anion | 80% | -0.6 | Tertiary Amine |
| Oxytetracycline | Tetracycline | 30S Ribosome | 460 | 34 | 6 | 10 | 2 | 0.23 | -1.89 | -2.2 | Anion | 90% | -0.69 | Tertiary Amine |
| Rolitetracycline | Tetracycline | 30S Ribosome | 527 | 23 | 5 | 10 | 4 | 0.09 | -0.25 | -0.45 | Anion | 73% | -0.52 | Tertiary Amine |
| Tetracycline | Tetracycline | 30S Ribosome | 444 | 31 | 5 | 9 | 2 | 0.19 | -0.88 | -1.23 | Anion | 83% | -0.66 | Tertiary Amine |

**Abbreviations:** Cephem, β-lactam subgroup comprising cephalosporins and cephamycins; Peni, β-lactam subgroup comprising penicillins; Penm, β-lactam subgroup comprising carbapenems; DNA synth, DNA synthesis; MOA, mechanism of action; MW, molecular weight; Rel PSA, relative polar surface area (%); HBD, hydrogen-bond donor count; #HBA, hydrogen-bond acceptor count; RB, rotatable bond count; Glob, globularity score; cLogP, calculated logP of the unionised compound; clogD7.4, calculated logD at pH 7.4; spp7.4, major chemical species at pH

7.4; % spp7.4, percentage abundance of the major chemical species at pH 7.4; Net charge$_{7.4}$, net charge at pH 7.4; Ionisable N, presence of an ionisable nitrogen.

**Table S3.2:** Physicochemical properties of antibiotics meeting Priority Group 2 Criteria.

| Name | Class | MOA | MW (Da) | Rel PSA (%) | HBD | HBA | RB | Glob | clogP | clogD$_{7.4}$ | spp$_{7.4}$ | % spp$_{7.4}$ | Net Charge$_{7.4}$ | Ion Nitrogen |
|---|---|---|---|---|---|---|---|---|---|---|---|---|---|---|
| Amikacin | Aminoglycoside | 30S Ribosome | 585 | 41 | 13 | 17 | 10 | 0.18 | -8.58 | -14.73 | Cation | 86% | +3.75 | Primary Amine |
| Arbekacin | Aminoglycoside | 30S Ribosome | 552 | 37 | 11 | 15 | 10 | 0.08 | -6.85 | -14.95 | Cation | 85% | +4.79 | Primary Amine |
| Dibekacin | Aminoglycoside | 30S Ribosome | 451 | 38 | 9 | 13 | 6 | 0.15 | -5.33 | -11.95 | Cation | 46% | +4.32 | Primary Amine |
| Gentamicin | Aminoglycoside | 30S Ribosome | 477 | 27 | 8 | 12 | 7 | 0.12 | -3.14 | -10.39 | Cation | 48% | +4.36 | Primary Amine |
| Isepamicin | Aminoglycoside | 30S Ribosome | 569 | 37 | 12 | 16 | 9 | 0.12 | -7.3 | -12.56 | Cation | 83% | +3.75 | Primary Amine |
| Kanamycin a | Aminoglycoside | 30S Ribosome | 484 | 43 | 11 | 15 | 6 | 0.08 | -7.06 | -11.73 | Cation | 47% | +3.35 | Primary Amine |
| Netilmicin | Aminoglycoside | 30S Ribosome | 475 | 28 | 8 | 12 | 8 | 0.06 | -3.53 | -9.74 | Cation | 54% | +4.14 | Primary Amine |
| Sisomicin | Aminoglycoside | 30S Ribosome | 447 | 33 | 8 | 12 | 6 | 0.13 | -4.32 | -10.43 | Cation | 45% | +4.27 | Primary Amine |
| Streptomycin | Aminoglycoside | 30S Ribosome | 581 | 43 | 14 | 19 | 9 | 0.12 | -7.58 | -12.2 | Cation | 83% | +2.83 | Secondary Amine |
| Tobramycin | Aminoglycoside | 30S Ribosome | 467 | 41 | 10 | 14 | 6 | 0.11 | -6.48 | -12.43 | Cation | 43% | +4.23 | Primary Amine |
| Cefepime | Cephm - Cephalosporin | Cell wall biosynthesis | 481 | 24 | 3 | 8 | 7 | 0.05 | -4.33 | -3.45 | Zwitterion | 100% | 0 | Pyridinium |
| Cefpirome | Cephm - Cephalosporin | Cell wall biosynthesis | 515 | 24 | 3 | 8 | 7 | 0.11 | -4.04 | -3.65 | Zwitterion | 100% | 0 | Pyridinium |
| Doripenem | Penem - Carbapenem | Cell wall biosynthesis | 420 | 29 | 5 | 7 | 6 | 0.06 | -5.56 | -5.61 | Zwitterion | 94% | -0.07 | Secondary Amine |
| Imipenem | Penem - Carbapenem | Cell wall biosynthesis | 299 | 29 | 4 | 6 | 6 | 0.11 | -3.8 | -3.8 | Zwitterion | 100% | 0 | Amidine |
| Lenapenem | Penem - Carbapenem | Cell wall biosynthesis | 399 | 21 | 5 | 7 | 8 | 0.06 | -4.83 | -6.47 | Cation | 99% | +0.99 | Secondary Amine |
| Meropenem | Penem - Carbapenem | Cell wall biosynthesis | 383 | 21 | 3 | 6 | 5 | 0.27 | -4.36 | -4.41 | Zwitterion | 91% | -0.09 | Secondary Amine |

| | | | | | | | | | | | | | | |
|---|---|---|---|---|---|---|---|---|---|---|---|---|---|---|
| Tomopenem | Penem - Carbapenem | Cell wall biosynthesis | 537 | 26 | 6 | 10 | 8 | 0.08 | -5.46 | -6.03 | Cation | 71% | +0.71 | Tertiary Amine |

**Abbreviations**: Cephem, β-lactam subgroup comprising cephalosporins and cephamycins; Penm, β-lactam subgroup comprising carbapenems; DNA synth, DNA synthesis; MOA, mechanism of action; MW, molecular weight; Rel PSA, relative polar surface area (%); HBD, hydrogen-bond donor count; HBA, hydrogen-bond acceptor count; RB, rotatable bond count; Glob, globularity score; cLogP, calculated logP of the unionised compound; cLogD7.4, calculated logD at pH 7.4; spp7.4, major chemical species at pH 7.4; % spp7.4, percentage abundance of the major chemical species at pH 7.4; Net charge7.4, net charge at pH 7.4; Ionisable N, presence of an ionisable nitrogen.

**Table S3.3:** Physicochemical properties of Antibiotics meeting Priority Group 3 Criteria.

| Name | Class | MOA | MW (Da) | Rel PSA (%) | HBD | HBA | RB | Glob | clogP | $clogD_{7.4}$ | $spp_{7.4}$ | % $spp_{7.4}$ | Net $Charge_{7.4}$ | Ion Nitrogen |
|---|---|---|---|---|---|---|---|---|---|---|---|---|---|---|
| Trovafloxacin | Fluoroquinolone | DNA synth | 416 | 21 | 2 | 7 | 3 | 0.05 | 0.19 | 0.19 | Zwitterion | 93% | +0.05 | Primary Amine |
| Garenoxacin | Fluoroquinolone | DNA synth | 426 | 15 | 2 | 6 | 5 | 0.06 | 2.02 | 1.92 | Zwitterion | 76% | -0.15 | Secondary Amine |
| Grepafloxacin | Fluoroquinolone | DNA synth | 359 | 15 | 2 | 6 | 3 | 0.06 | 0.16 | 0.15 | Zwitterion | 92% | +0.05 | Secondary Amine |
| Sparfloxacin | Fluoroquinolone | DNA synth | 392 | 19 | 3 | 7 | 3 | 0.08 | 0.12 | 0.11 | Zwitterion | 88% | +0.11 | Secondary Amine |
| Temafloxacin | Fluoroquinolone | DNA synth | 417 | 14 | 2 | 6 | 3 | 0.11 | 1.21 | 1.21 | Zwitterion | 90% | +0.07 | Secondary Amine |
| Difloxacin | Fluoroquinolone | DNA synth | 399 | 12 | 1 | 6 | 3 | 0.09 | 1.27 | 1.25 | Zwitterion | 83% | +0.05 | Tertiary Amine |

**Abbreviations:** DNA synth, DNA synthesis; MOA, mechanism of action; MW, molecular weight; Rel PSA, relative polar surface area (%); #HBD, hydrogen-bond donor count; #HBA, hydrogen-bond acceptor count; #RB, rotatable bond count; Glob, globularity score; cLogP, calculated logP of the unionised compound; cLogD7.4, calculated logD at pH 7.4; spp7.4, major chemical species at pH 7.4; % spp7.4, percentage abundance of the major chemical species at pH 7.4; Net charge7.4, net charge at pH 7.4; Ionisable N, presence of an ionisable nitrogen.

**Table S3.4:** Group 1 Prioritised pollutants shown as their major microspecies at pH 7.4.

| Name | Amphetamine | Methylamine | Sitagliptin |
|---|---|---|---|
| **Structure** | 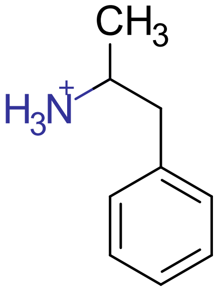<br> | 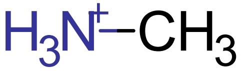<br> | 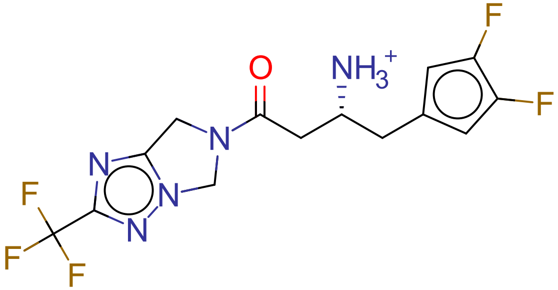<br> |

**Table S3.5:** Group 1 Prioritised pollutants shown as their major microspecies at pH 7.4 continued.

| Name | Metformin | Guanylurea | Benzoylecgonine | Codeine |
|---|---|---|---|---|
| **Structure** | 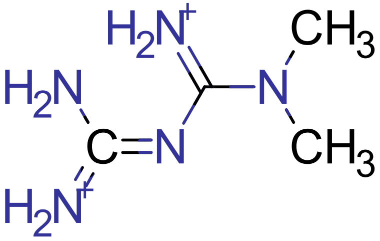<br> | 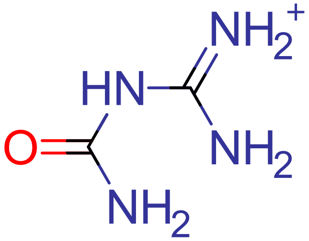<br> | 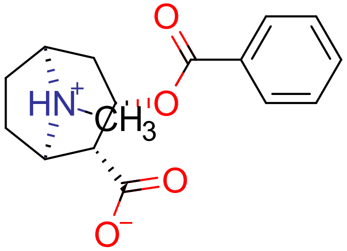<br> | 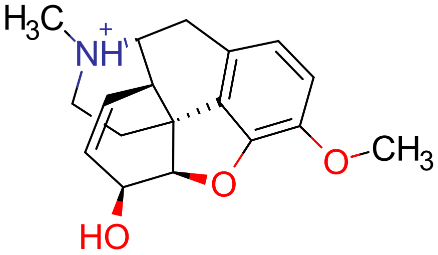<br> |

**Table S3.6:** Group 2 Prioritised pollutants shown as their major microspecies at pH 7.4.

| **Name** | **Gabapentin** | **Atenolol** | **Sotalol** | **Morphine** |
| --- | --- | --- | --- | --- |
| **Structure** | 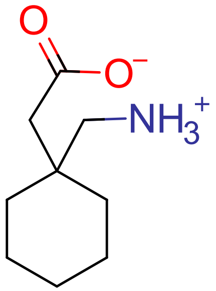 | 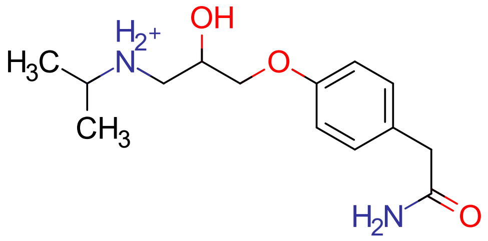 | 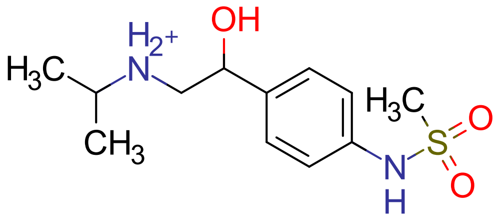 | 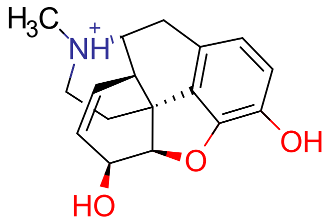 |

**Table S3.7:** Group 3 Prioritised pollutants shown as their major microspecies at pH 7.4.

| **Name** | **Ketamine** | **Sertraline** | **Lidocaine** | **Cocaine** |
| --- | --- | --- | --- | --- |
| **Structure** | 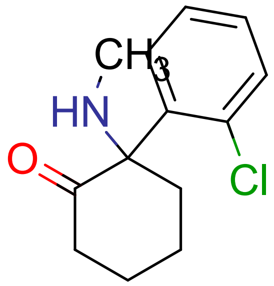 | 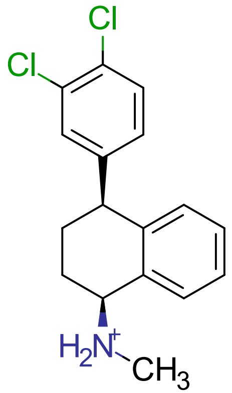 | 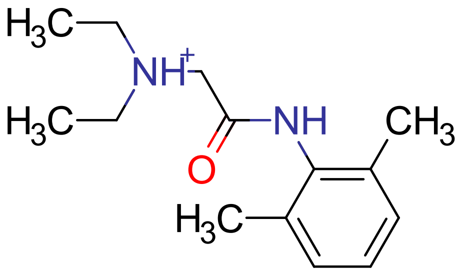 | 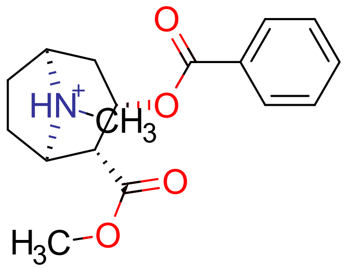 |

**Table S3.8:** Group 3 Prioritised pollutants shown as their major microspecies at pH 7.4 continued.

| Name | Venlafaxine | Citalopram | Amitriptyline |
| --- | --- | --- | --- |
| **Structure** | 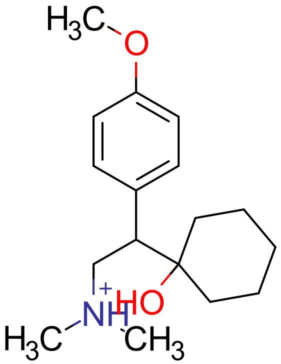 | 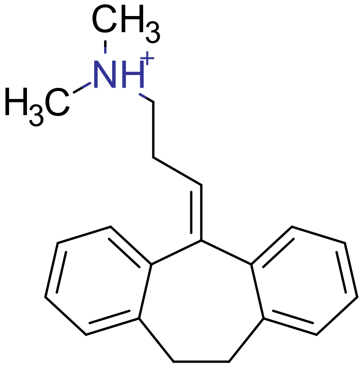 | 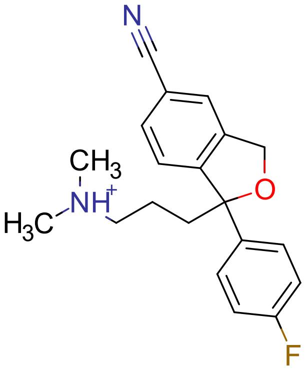 |
