## Supplementary_File_4 for "A novel approach to identify aquatic pollutants that could select for antimicrobial resistance: compound prioritisation for environmental risk assessment research"

Contains infromation relating to PCA of nine physicochemical properties including molecular weight.

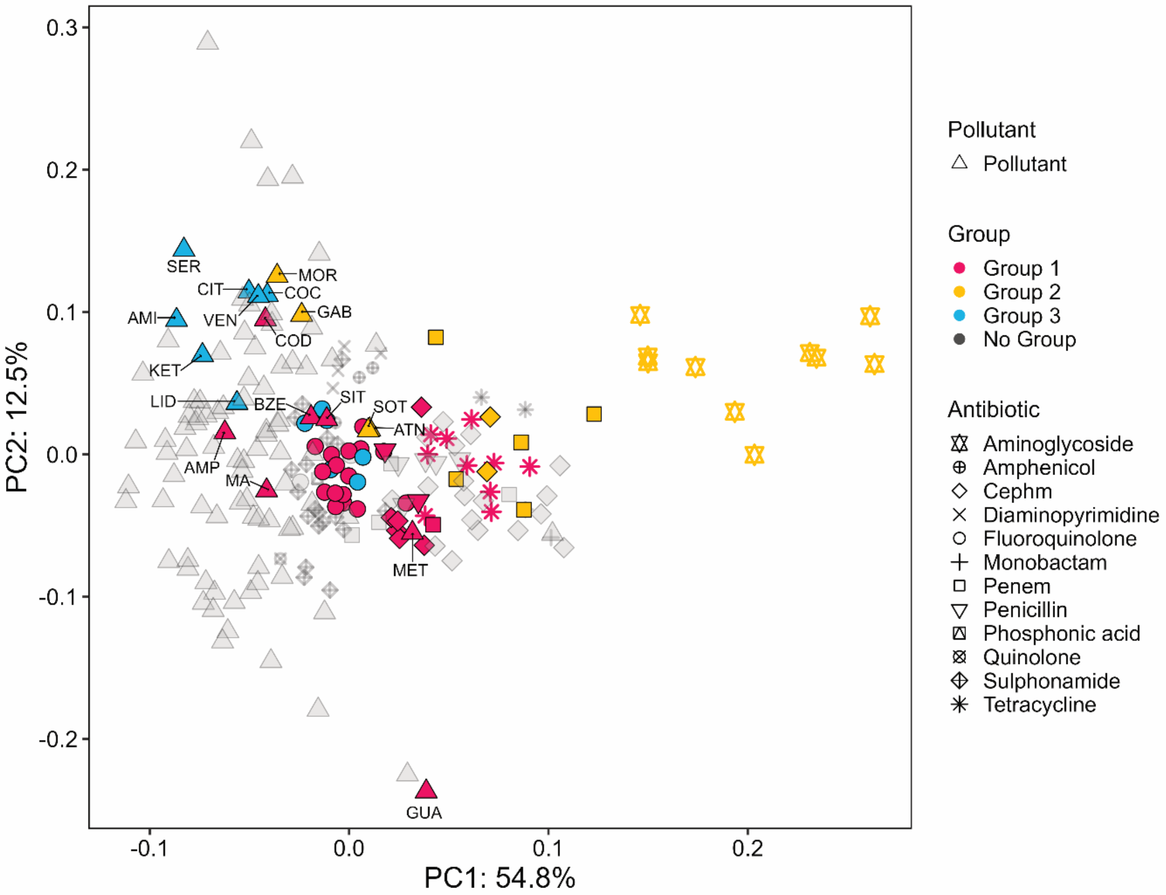


**Figure S4.1:** PCA plot (PC1 vs PC2) of nine physicochemical properties: molecular weight, hydrogen bond donor count, hydrogen bond acceptor count, $cLogD_{7.4}$, cLogP, relative PSA, rotatable bond count, globularity score and net charge at pH 7.4. Points represent compounds, coloured by prioritisation group and shaped by type. Prioritised pollutants are labelled. **Abbreviations:** AMI, Amitriptyline; AMP, Amphetamine; ATN, Atenolol; BZE,

Benzoylecgonine; CIT, Citalopram; COC, Cocaine; COD, Codeine; GAB, Gabapentin; GUA, Guanylurea; KET, Ketamine; LID, Lidocaine; MA, Methylamine; MET, Metformin; MOR, Morphine; SER, Sertraline; SIT, Sitagliptin; SOT, Sotalol; VEN, Venlafaxine.

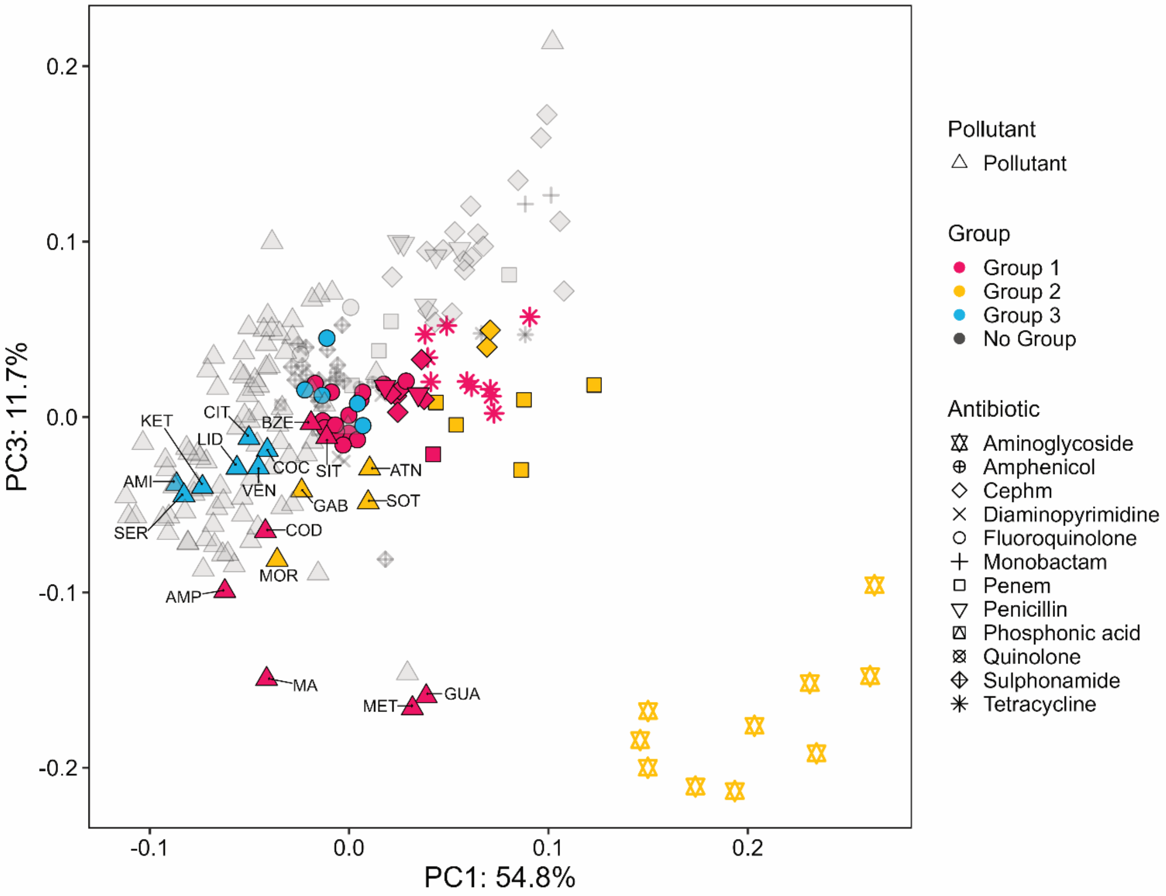



**Figure S4.2:** PCA plot (PC1 vs PC3) of nine physicochemical properties: molecular weight, hydrogen bond donor count, hydrogen bond acceptor count, $cLogD_{7.4}$, cLogP, relative PSA, rotatable bond count, globularity score and net charge at pH 7.4. Points represent compounds, coloured by prioritisation group and shaped by type. Prioritised pollutants are labelled. **Abbreviations:** AMI, Amitriptyline; AMP, Amphetamine; ATN, Atenolol; BZE, Benzoylecgonine; CIT, Citalopram; COC, Cocaine; COD, Codeine; GAB, Gabapentin; GUA, Guanylurea; KET, Ketamine; LID, Lidocaine; MA, Methylamine; MET, Metformin; MOR, Morphine; SER, Sertraline; SIT, Sitagliptin; SOT, Sotalol; VEN, Venlafaxine.

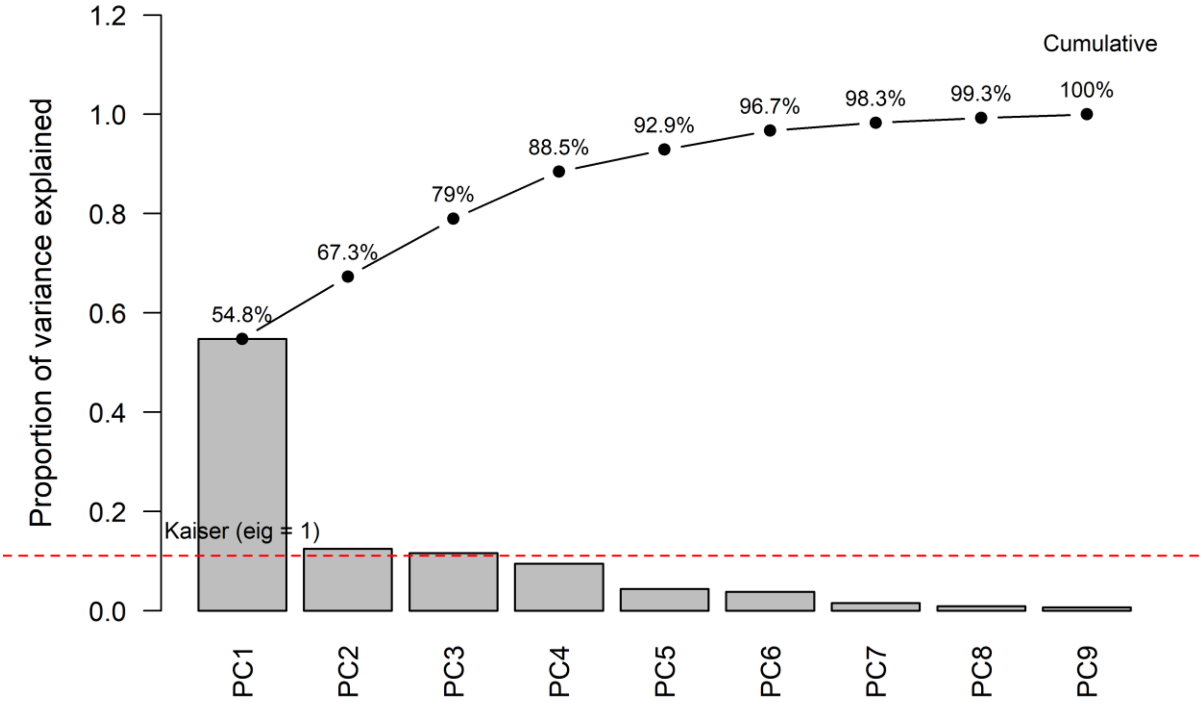


**Figure S4.3:** Scree plot showing the proportion of variance explained by first nine principal components and the cumulative variance explained. The red dash represents the Kaiser threshold (eigenvalue = 1).

**Table S4.1:** PCA eigenvalues and variance explained for PC1 – PC9, rounded to 2 decimal places.

| PC | Eigenvalue | Proportion Explained | Cumulative |
| --- | --- | --- | --- |
| PC1 | 4.93 | 54.79% | 54.79% |
| PC2 | 1.13 | 12.54% | 67.33% |
| PC3 | 1.05 | 11.66% | 78.99% |
| PC4 | 0.85 | 9.48% | 88.48% |
| PC5 | 0.40 | 4.41% | 92.89% |
| PC6 | 0.34 | 3.83% | 96.72% |
| PC7 | 0.14 | 1.59% | 98.31% |
| PC8 | 0.09 | 0.96% | 99.27% |
| PC9 | 0.07 | 0.73% | 100% |

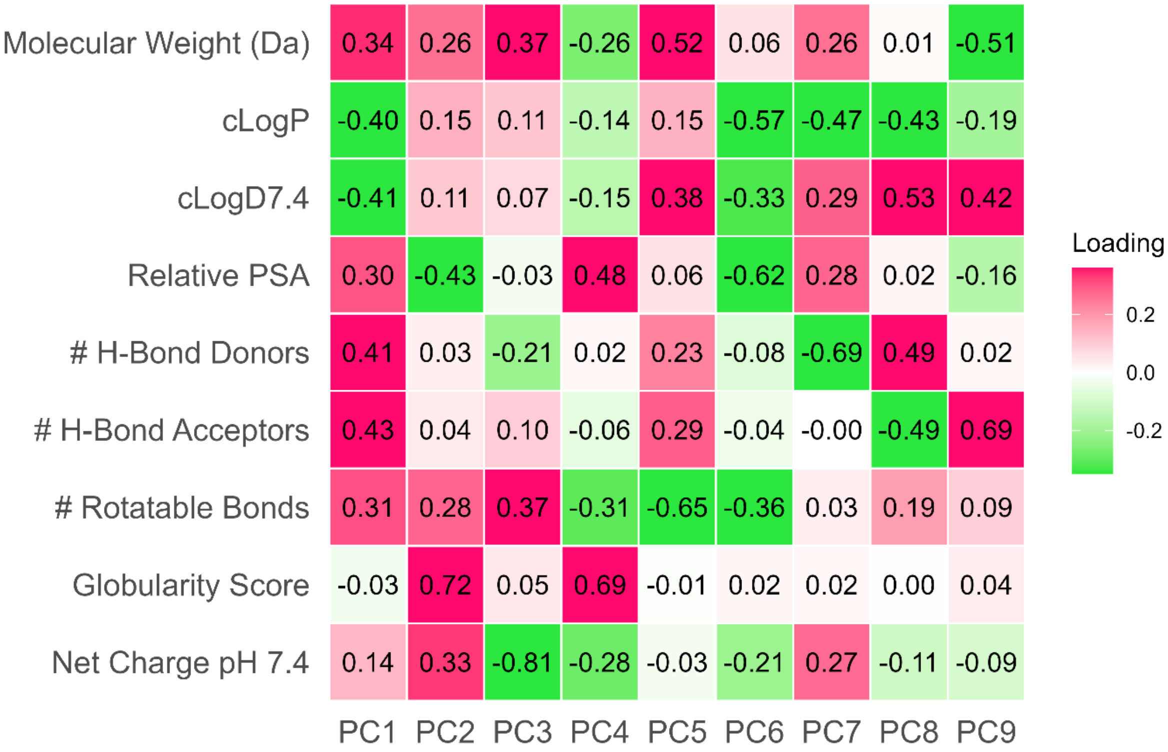


**Figure S4.4.** Heatmap of PCA loadings for each parameter in PC1–PC9, highlighting the parameters with the largest absolute contributors to each principal component.

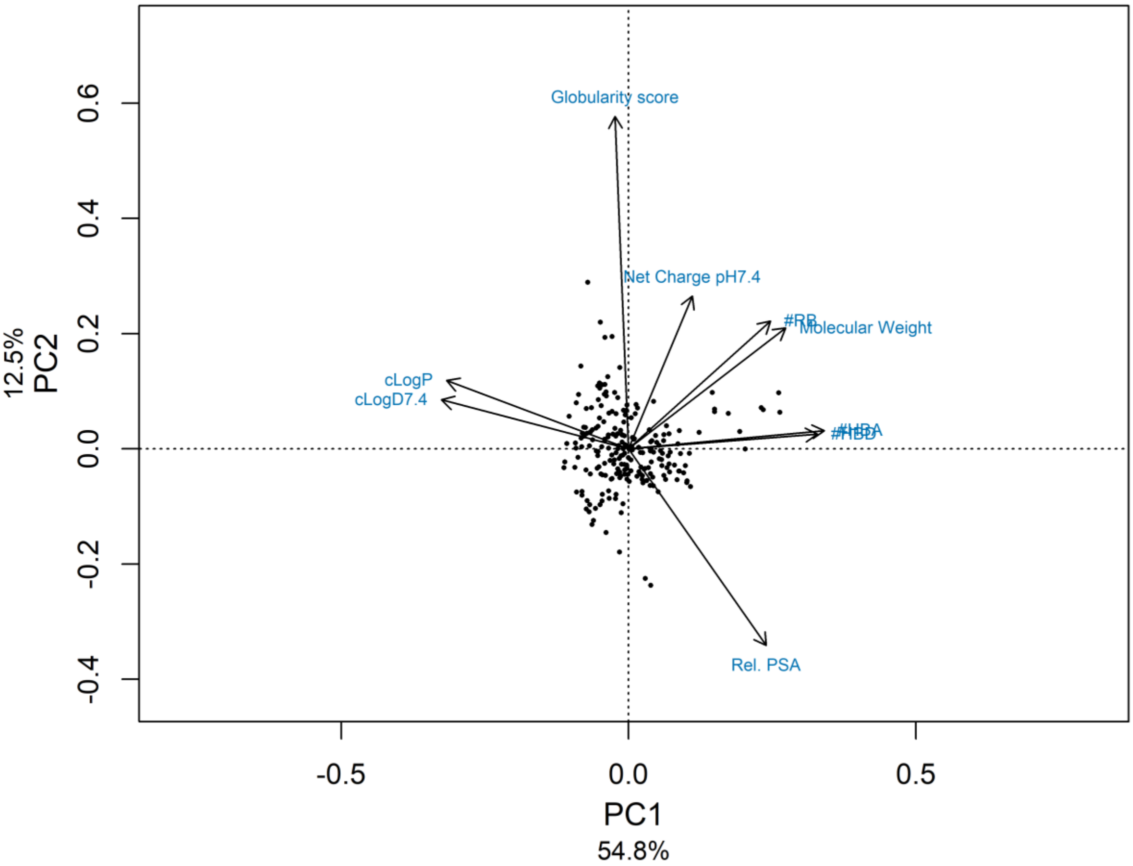


**Figure S4.5:** PCA biplot of PC1 versus PC2 showing compound scores for both antibiotic and pollutant datasets (represented by plotted points) and variable loadings (represented by arrows). **Abbreviations**: RBs, Rotatable bond count; HBD, Hydrogen bond donor count; HBD, Hydrogen bond acceptor count; Rel. PSA, Relative polar surface area.

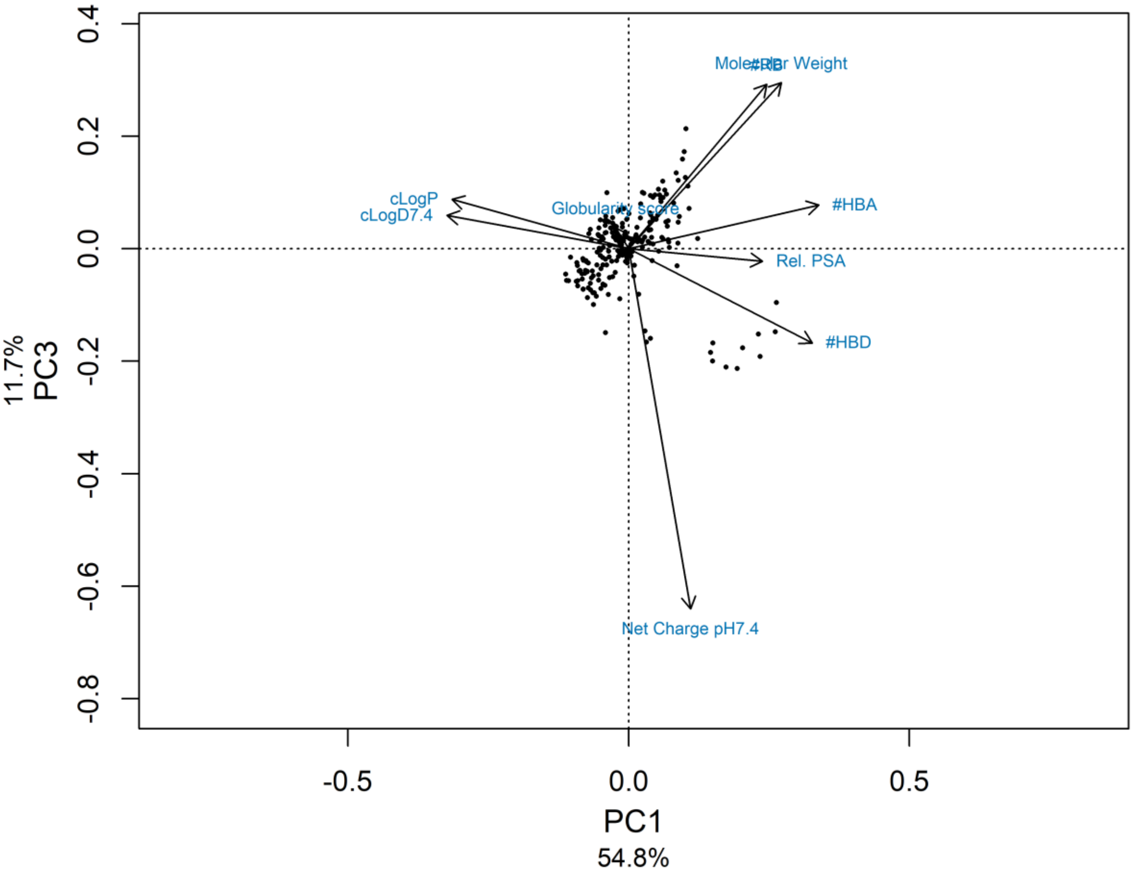


**Figure S4.6:** PCA biplot of PC1versus PC3 showing compound scores for both antibiotic and pollutant datasets (represented by plotted points) and variable loadings (represented by arrows). **Abbreviations**: RBs, Rotatable bond count; HBD, Hydrogen bond donor count; HBD, Hydrogen bond acceptor count; Rel. PSA, Relative polar surface area.

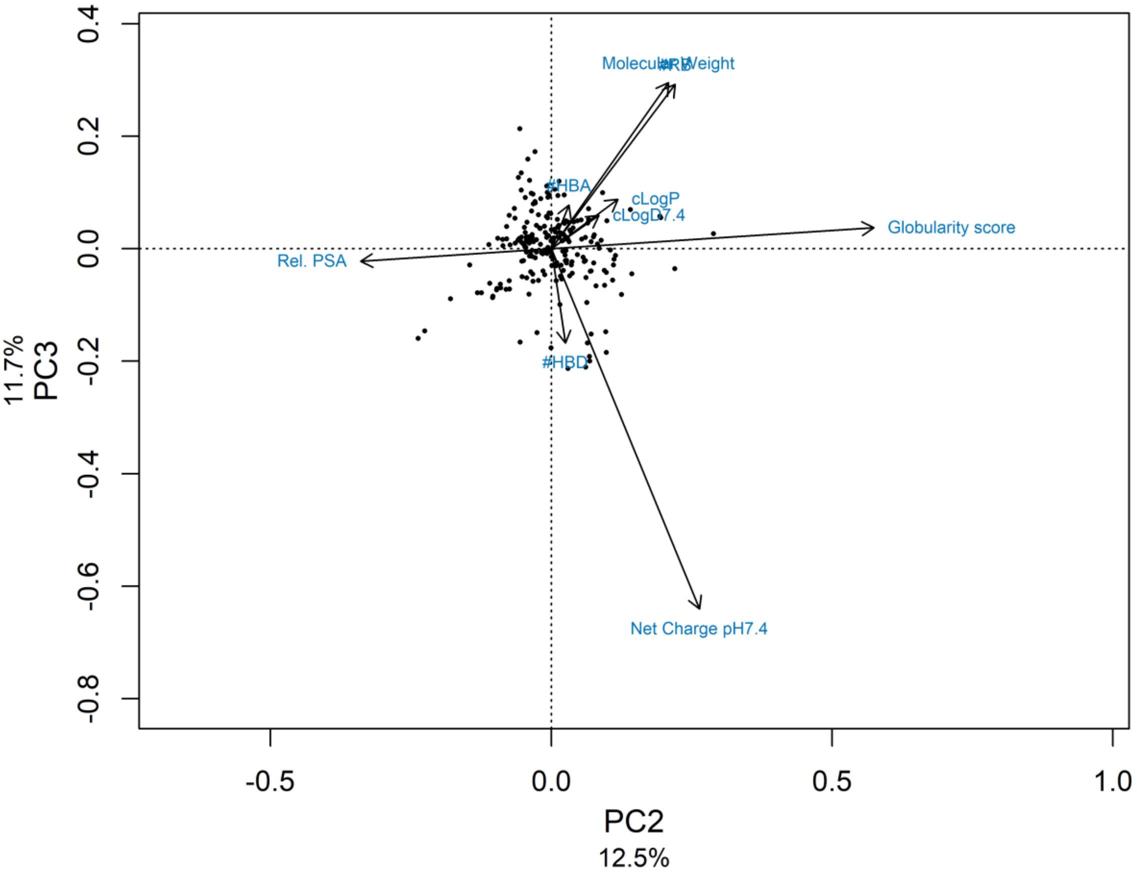


**Figure S4.7:** PCA biplot of PC2 versus PC3 showing compound scores for both antibiotic and pollutant datasets (represented by plotted points) and variable loadings (represented by arrows). **Abbreviations**: RBs, Rotatable bond count; HBD, Hydrogen bond donor count; HBD, Hydrogen bond acceptor count; Rel. PSA, Relative polar surface area.

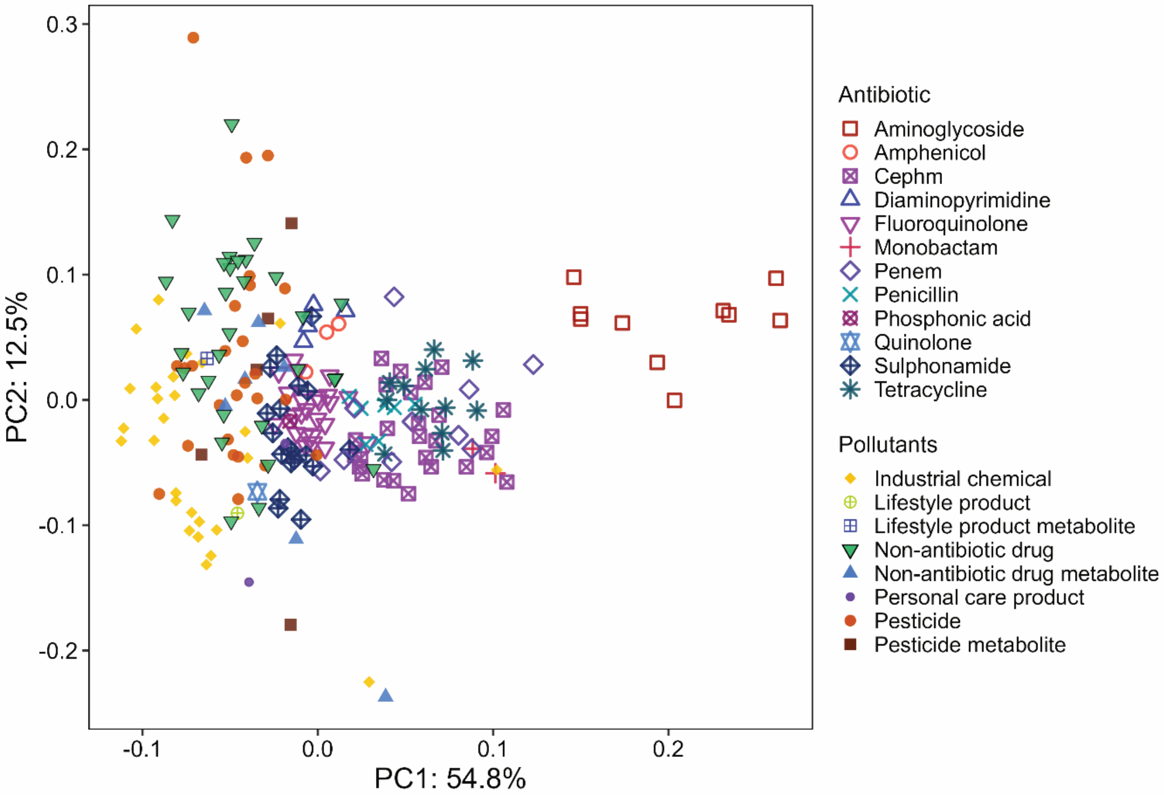



**Figure S4.8:** PCA plot of nine physicochemical properties (PC1 vs PC2). Points represent compounds, Points represent compounds, coloured and shaped by antibiotic class and pollutant use type.

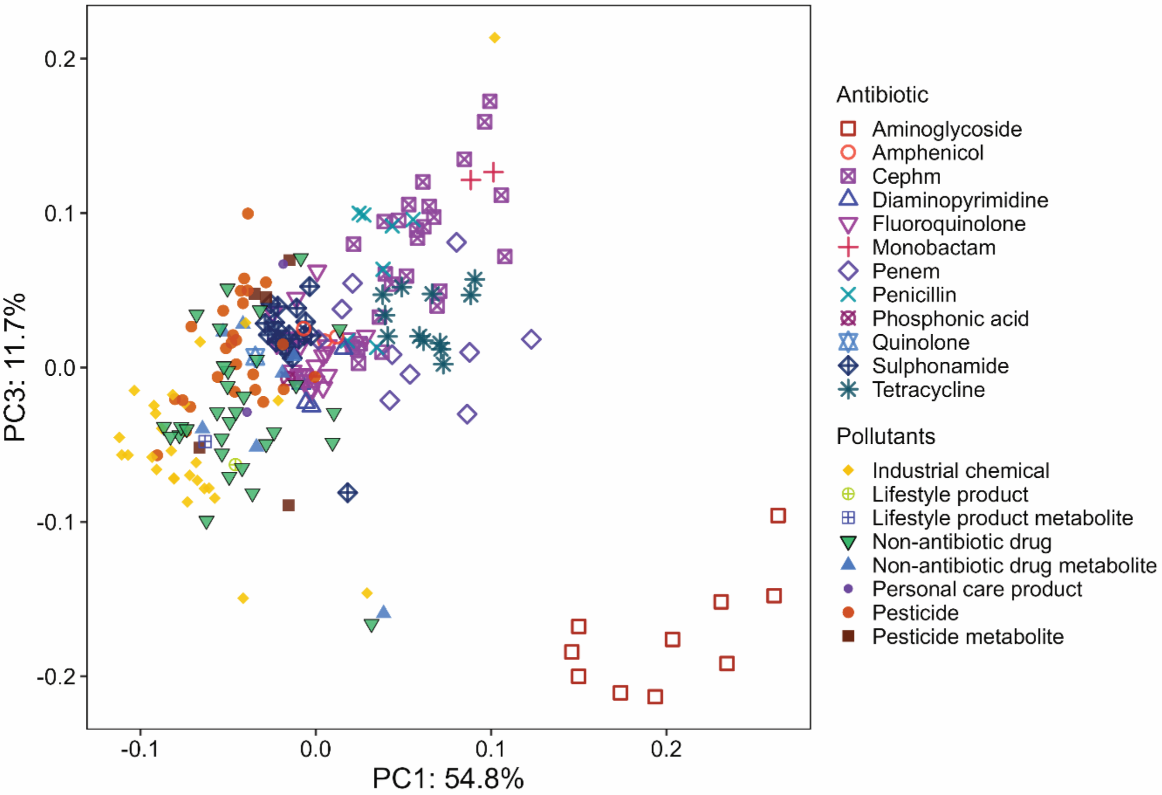


**Figure S4.9:** PCA plot of nine physicochemical properties (PC1 vs PC3). Points represent compounds, Points represent compounds, coloured and shaped by antibiotic class and pollutant use type.

### PERMANOVA of nine physiochemical properties

Pairwise PERMANOVA of nine physicochemical properties (molecular weight, hydrogen bond donor count, hydrogen bond acceptor count, $cLogD_{7.4}$, cLogP, relative PSA, rotatable bond count, globularity score and net charge at pH 7.4), showed significant differences between antibiotics and pollutants in Group 1 ($R^2 = 0.21$, pseudo-F = 10.94, adjusted $p = 0.0003$***), Group 2 ($R^2 = 0.35$, pseudo-F = 10.08, adjusted $p = 0.0008$***), and Group 3 ($R^2 = 0.67$, pseudo-F = 22.70, adjusted $p = 0.0012$**). However, Group 1 and Group 2 showed weaker separation between antibiotics and pollutants than Group 3, based on their smaller PERMANOVA effect sizes ($R^2$ = 0.21 and 0.35 vs 0.67). Permutation-based tests of multivariate dispersion showed significant difference in dispersion between antibiotics and pollutants in Priority Group 1 ($F = 11.20$, adjusted $p = 0.01$*), but not in Group 2 ($F = 1.72$, adjusted $p = 0.23$) and Group 3 ($F = 6.03$, adjusted $p = 0.07$). This suggests that the PERMANOVA results for Priority Group 1 may be influenced by differences in multivariate dispersion, while the results for Priority Groups 2 and were not primarily driven by significant dispersion differences.
