## Supplementary_File_5 for "A novel approach to identify aquatic pollutants that could select for antimicrobial resistance: compound prioritisation for environmental risk assessment research"

Contains infromation relating to PCA of eight physicochemical properties excluding molecular weight.

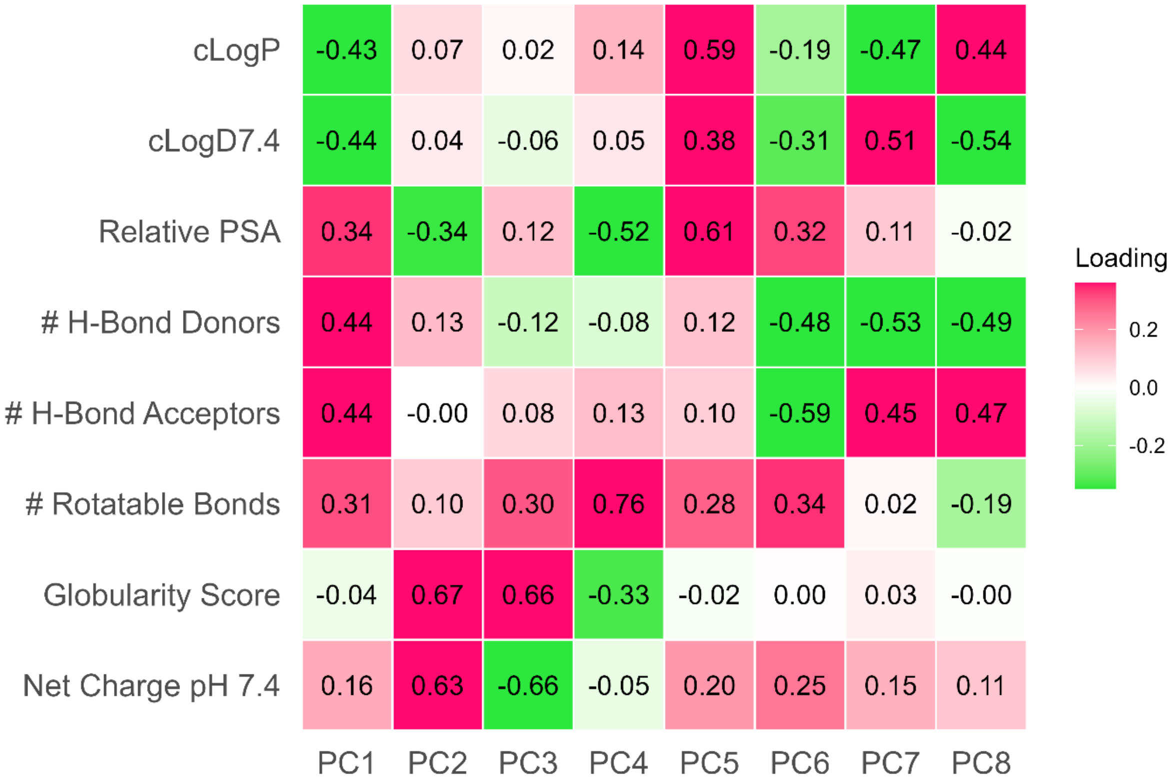



**Figure S5.1:** Heatmap of PCA loadings for each parameter in PC1–PC8, highlighting the parameters with the largest absolute contributors to each principal component.

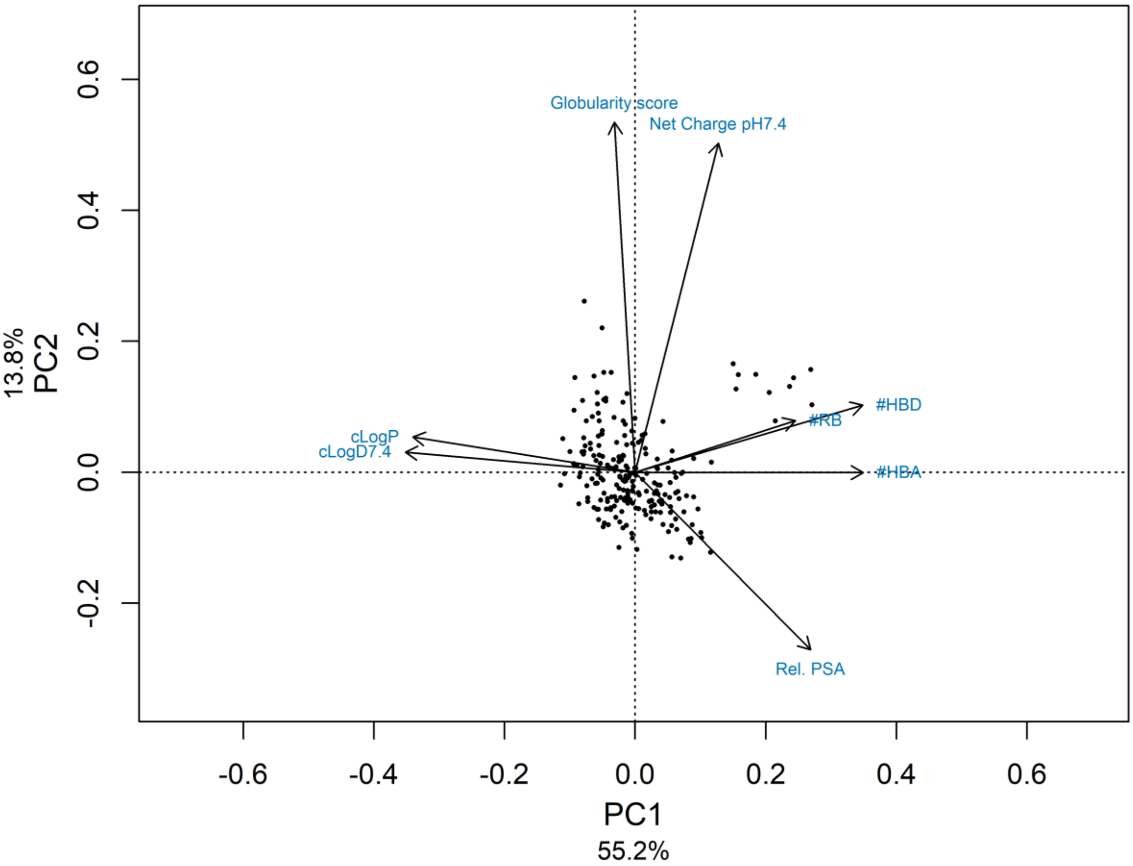


**Figure S5.2:** PCA biplot of PC1 versus PC2 showing compound scores for both antibiotic and pollutant datasets (represented by plotted points) and variable loadings (represented by arrows). **Abbreviations**: RBs, Rotatable bond count; HBD, Hydrogen bond donor count; HBD, Hydrogen bond acceptor count; Rel. PSA, Relative polar surface area.

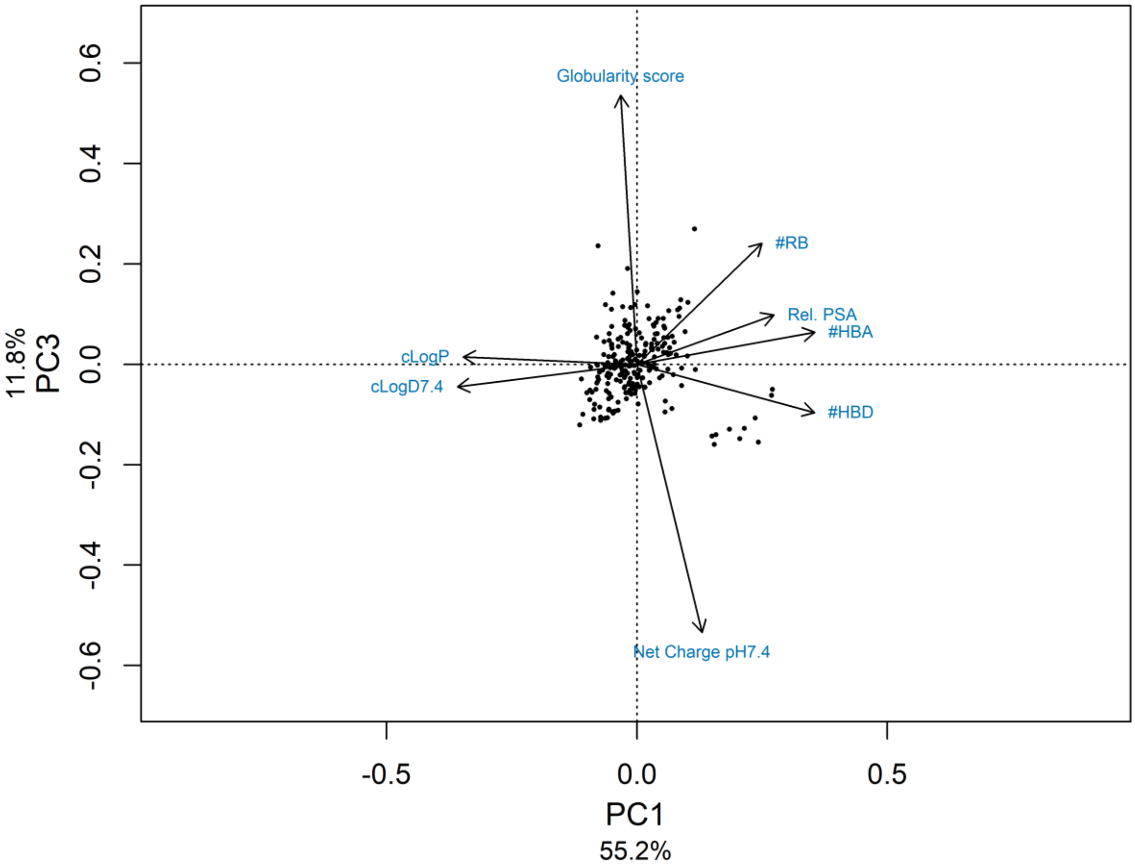


**Figure S5.3:** PCA biplot of PC1 versus PC3 showing compound scores for both antibiotic and pollutant datasets (represented by plotted points) and variable loadings (represented by arrows). **Abbreviations**: RBs, Rotatable bond count; HBD, Hydrogen bond donor count; HBD, Hydrogen bond acceptor count; Rel. PSA, Relative polar surface area.

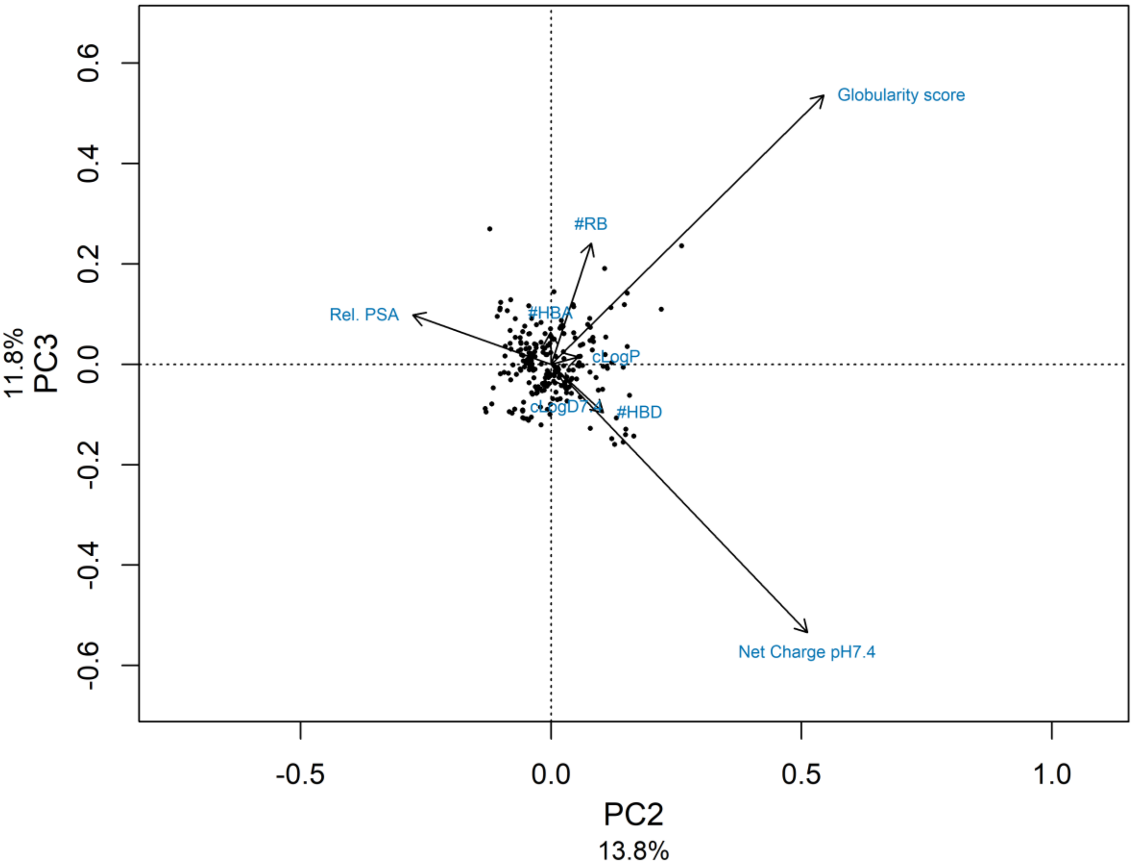


**Figure S5.4:** PCA biplot of PC2 versus PC3 showing compound scores for both antibiotic and pollutant datasets (represented by plotted points) and variable loadings (represented by arrows). **Abbreviations**: RBs, Rotatable bond count; HBD, Hydrogen bond donor count; HBD, Hydrogen bond acceptor count; Rel. PSA, Relative polar surface area.

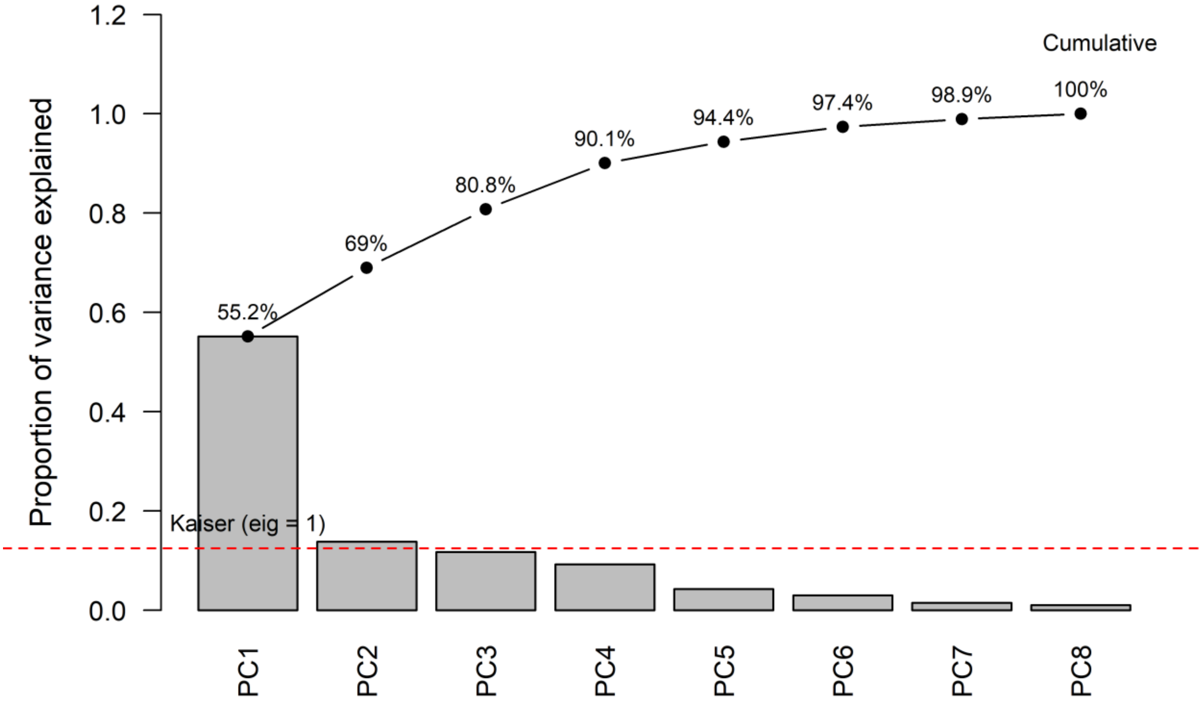


**Figure S5.5:** Scree plot showing the proportion of variance explained by first eight principal components and the cumulative variance explained. The red dash represents the Kaiser threshold (eigenvalue = 1).

**Table S5.1:** PCA eigenvalues and variance explained for PC1 – PC8, rounded to two decimal places.

| PC | Eigenvalue | Proportion Explained | Cumulative |
|---|---|---|---|
| PC1 | 4.41 | 55.16% | 55.16% |
| PC2 | 1.11 | 13.84% | 69% |
| PC3 | 0.94 | 11.77% | 80.77% |
| PC4 | 0.74 | 9.30% | 90.07% |
| PC5 | 0.35 | 4.31% | 94.38% |
| PC6 | 0.24 | 3.01% | 97.39% |
| PC7 | 0.12 | 1.53% | 98.92% |
| PC8 | 0.09 | 1.08% | 100% |

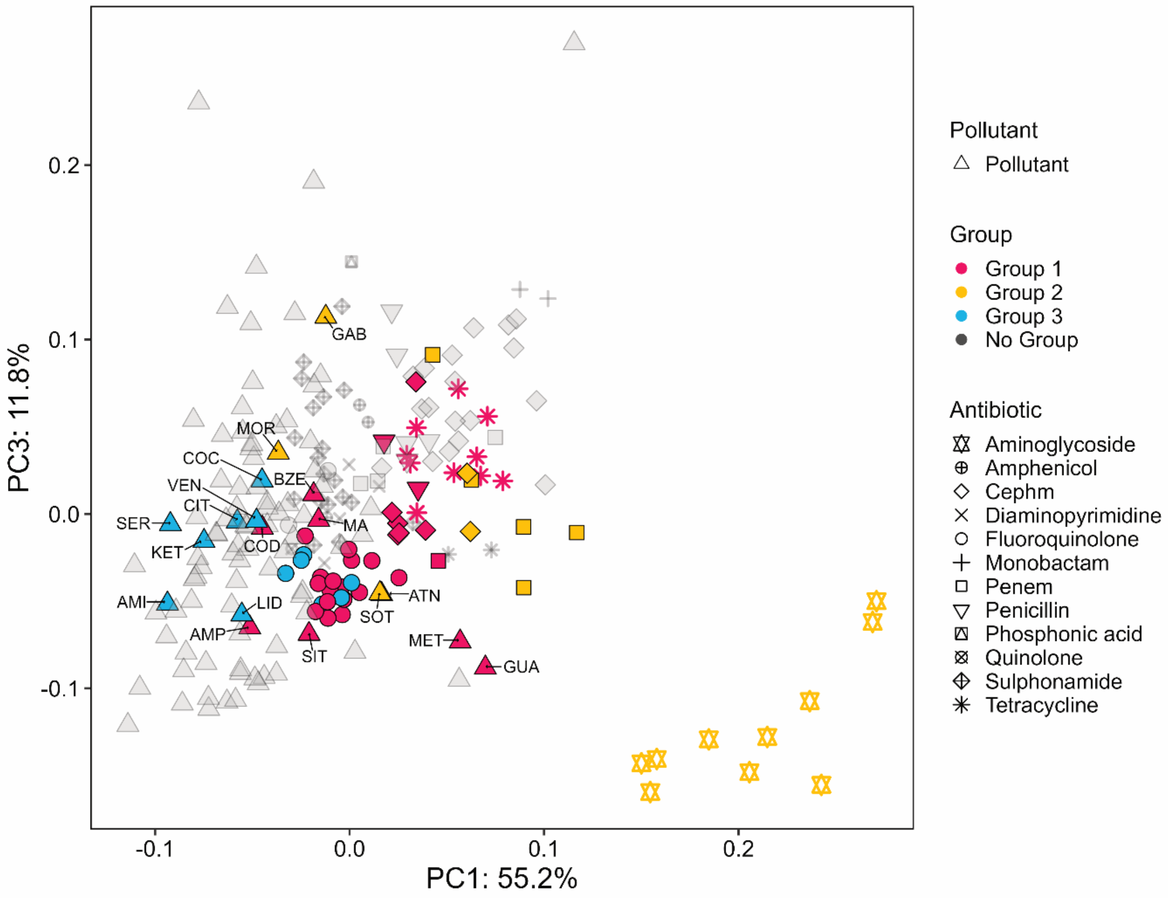


**Figure S5.6:** PCA plot of physicochemical properties (PC1 vs PC3). Points represent compounds, coloured by prioritisation group and shaped by pollutant and antibiotic class. **Abbreviations:** AMI, Amitriptyline; AMP, Amphetamine; ATN, Atenolol; BZE, Benzoylecgonine; CIT, Citalopram; COC, Cocaine; COD, Codeine; GAB, Gabapentin; GUA, Guanylurea; KET, Ketamine; LID, Lidocaine; MA, Methylamine; MET, Metformin; MOR, Morphine; SER, Sertraline; SIT, Sitagliptin; SOT, Sotalol; VEN, Venlafaxine.

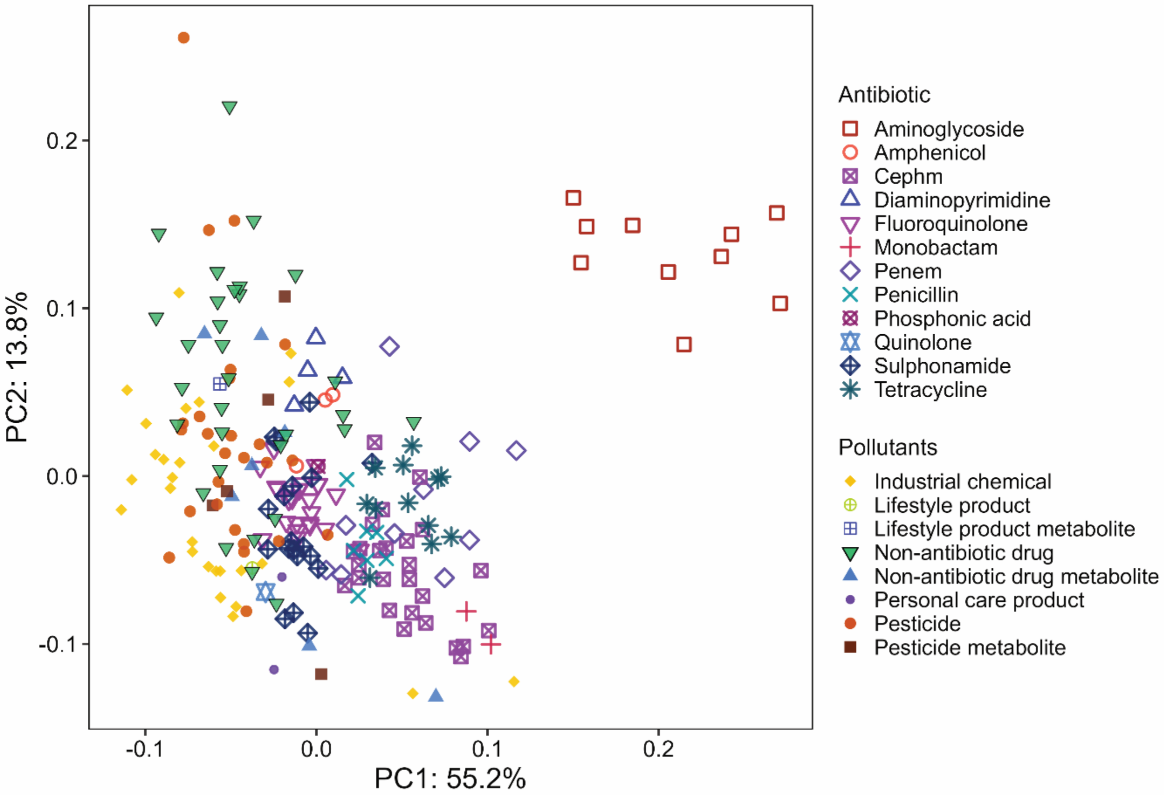



**Figure S5.7:** PCA plot of physicochemical properties (PC1 vs PC2). Points represent compounds, antibiotics coloured and shaped by chemical class, pollutants shaped by use category.

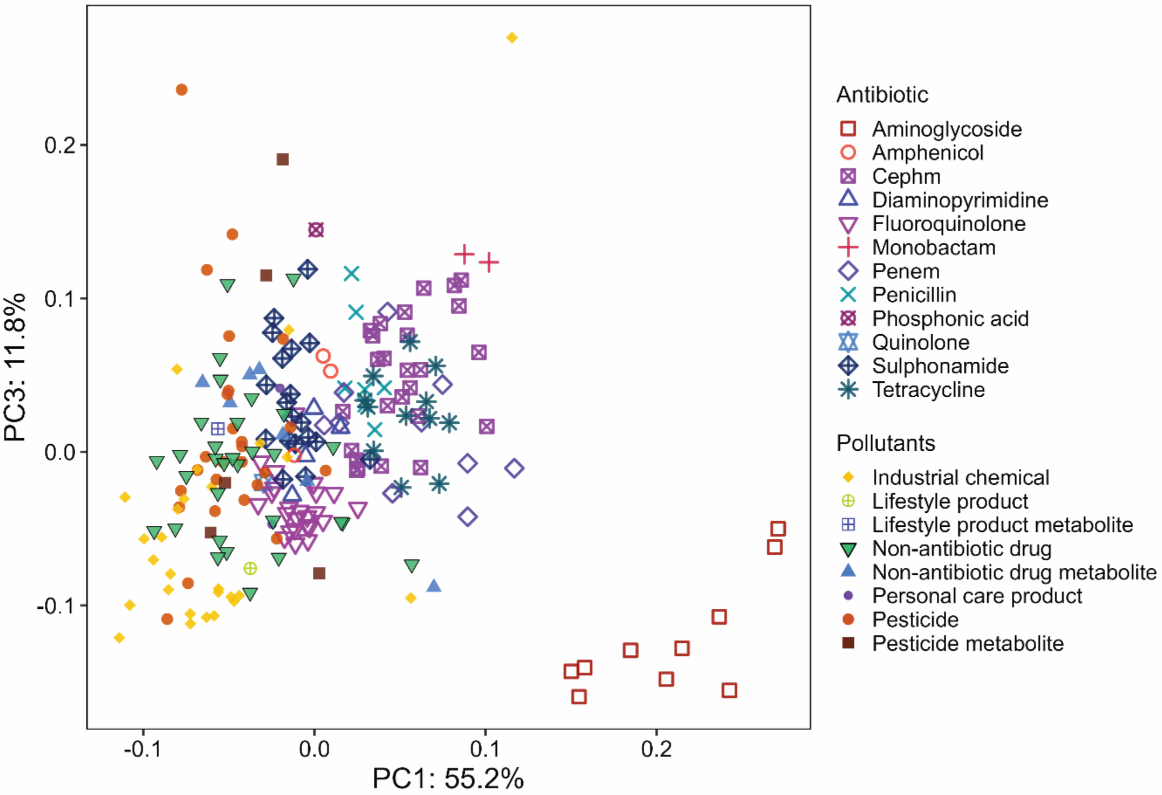



**Figure S5.8:** PCA plot of physicochemical properties (PC1 vs PC3). Points represent compounds, antibiotics coloured and shaped by chemical class, pollutants shaped by use category.
